# Single-Cell Analysis Reveals Ligand-Specific Glucocorticoid Control of Fibroblast Fate and Immune Resolution During Vocal Fold Repair

**DOI:** 10.64898/2026.12.15.773902

**Authors:** Ryosuke Nakamura, Hannah Weber, Gregory Putzel, Francesca Serraino, Rachel Ruoff, Alejandro Pironti, Gary Gartling, Ryan C. Branski, Michael J. Garabedian

## Abstract

Vocal fold (VF) injury triggers inflammation and tissue remodeling, leading to fibrosis and voice dysfunction. However, the cellular mechanisms underlying VF repair and the rationale for glucocorticoid therapy selection remain ill-defined. Using single-cell RNA sequencing, we generated a cellular atlas of the rat VF during homeostasis, injury, and treatment with clinically used glucocorticoids. Injury induced extensive stromal and immune remodeling, characterized by macrophage recruitment and expansion of activated myofibroblasts associated with fibrosis. We identified four distinct fibroblast populations with potentially different roles in tissue maintenance and repair. Glucocorticoid treatments produced distinct effects on cellular composition and gene expression. Dexamethasone and methylprednisolone preserved fibroblast populations associated with tissue homeostasis while attenuating inflammatory and pro-fibrotic responses. Triamcinolone acetonide exerted the strongest effects, suppressing activated fibroblast and myeloid programs and promoting inflammation resolution. Cell-cell communication analysis revealed glucocorticoid-dependent regulation fibroblast-macrophage signaling. These findings provide a framework for understanding VF repair and support a mechanistically-informed approach to glucocorticoid selection for treating VF injury.

## INTRODUCTION

The vocal folds (VFs) are highly specialized, multilayered tissues essential for voice production, airway protection, and respiratory modulation^1^. During phonation, the VFs are subjected to intense biomechanical stress, shear forces, and repeated mechanical injury. Although the lamina propria is typically resilient, repeated or severe injury can lead to dysregulated wound healing characterized by inflammation and fibrosis, resulting in impaired VF pliability and vocal quality. Fibrotic VF remodeling underlies many chronic voice disorders, which affect over 20 million Americans and result in significant healthcare and occupational burden^2^. Despite their prevalence, the molecular and cellular pathways governing VF injury and repair remain poorly defined^3^.

Although glucocorticoid (GC) injection to the VFs is common to reduce VF inflammation and prevent fibrotic scarring, clinical outcomes are unpredictable, and the choice of GC is based on physician preference rather than evidence-based criteria^4^. Our prior studies demonstrated distinct GCs used clinically including dexamethasone (Dex), methylprednisolone (Pred) and triamcinolone acetonide (TA), differentially regulate pro-fibrotic and anti-inflammatory gene expression, suggesting drug-specific effects on GR-mediated transcriptional programs^5,6^. How these transcriptional effects are distributed across individual VF cell types *in vivo* remains unknown.

To address this gap, we performed single-cell RNA sequencing (scRNA-seq) on rat VFs. By profiling gene expression at single-cell resolution, we sought to construct a comprehensive cellular atlas of the VF during homeostasis, injury, and GC-modulated repair. This approach enables identification of transcriptionally distinct cell populations including fibroblasts, epithelial cells, immune cells, and endothelial cells and allows assessment of GC-dependent responses following injury.

Here, we report the generation of a single-cell transcriptome atlas from rat VF tissues under normal, injured, and injured with GC treatment conditions at early and late time points. Characterizing the cellular landscape at the single cell level reveals previously unappreciated heterogeneity among fibroblast and immune cell subsets and highlights the divergent, cell-type-specific responses to Dex, TA, and Pred. We also performed differential gene expression analysis comparing injured and non-injured vocal folds to identify cell type-specific transcriptional responses to injury and cell-cell communication analysis between fibroblasts and activated macrophages to identify signaling pathways differentially regulated by individual GCs. These findings establish a foundational resource to understand the molecular basis of GC action in the larynx and offer a framework to improve therapeutic strategies in the treatment of VF injury and scarring.

## STAR□Methods

### KEY RESOURCES TABLE

| REAGENT OR RESOURCE | SOURCE | IDENTIFIER |
|---|---|---|
| Chemicals, peptides, and recombinant proteins |  |  |
| Dexamethason | Hikma Pharmaceuticals | 00641036725 |
| Methylprednisolone | Pfizer | 0009-3073-22 |
| Triamcinolone | AuroMedics Pharma | 70121-1049-1 |
| Elastase | Worthington | LS006365 |
| Dispase II | Millipore-Sigma | D4693-1G |
| Collagenase | Millipore-Sigma | C0130-500MG |
| DNase I | Millipore-Sigma | DN25-100MG |
| Hyaluronidase | Millipore-Sigma | H3506-500MG |
| Critical commercial assays |  |  |
| PIPseq™ T20 3′ Single Cell RNA Kit v4.0 | Fluent Biosciences | FBS-SCR-T20-4-V4-4 |
| Deposited data |  |  |
| scRNA-seq data | This article | GEO: GSE323358 |
| Experimental models: Organisms/strains |  |  |
| Rat: Crl:CD(SD) | Charles River Laboratories | N/A |
| Software and algorithms |  |  |
| Seurat | Satija Lab, New York Genome Center | https://cran.r-project.org/web/packages/Seurat/index.html |
| CellPhoneDB | VenTo Lab, the Sanger Wellcome Institute | https://github.com/ventolab/cellphonedb-data/releases/tag/v5.0.0 |
| PIPseeker | Fluent BioScience | https://www.fluentbio.com/products/pipseeker-software-for-data-analysis/ |
| Other |  |  |
| Visera Elite Video System | Olympus | OTV-S190 |
| Visera Elite Xenon light source | Olympus | CLV-S190 |
| Visera Elite HD Autoclavable Camera Head | Olympus | OTV-S7PROH-HD-10E |
| Hopkins II Autoclavable Telescope | Karl Storz | 28719BA |
| NovaSeq X Plus | Illumina | 20084804 |

### EXPERIMENTAL MODEL AND STUDY PARTICIPANT DETAILS

Ten male and ten female Sprague-Dawley rats (14 weeks old) were obtained from Charles River Laboratories (Wilmington, MA). All animal procedures were approved by the Institutional Animal Care and Use Committee (IACUC) at the New York University Grossman School of Medicine (Protocol No. PROTO202300035) and conducted in accordance with institutional guidelines. At the end of the experiments, all rats were euthanized via exposure to CO□ gas.

### METHOD DETAILS

#### Rat Vocal Fold Injury and Glucocorticoid Injection

VF injury was induced as previously described^7^. Intraperitoneal injection of ketamine hydrochloride (90mg/kg), xylazine hydrochloride (8mg/kg), and atropine sulfate (50µg/kg) was performed to anesthetize rats and reduce oral secretions. Following topical administration of 1% lidocaine and 0.5mg/mL epinephrine, the mucosa of both right and left VFs was incised using a 25-gauge needle under endoscopic guidance (Visera Elite, Olympus, Tokyo, Japan); the underlying skeletal muscle was preserved. Seven days after injury, 5µL of saline, 1% dexamethasone (Hikma Pharmaceuticals, Berkeley Heights, NJ), 4% methylprednisolone (Pfizer, New York, NY), or 4% triamcinolone (AuroMedics Pharma, East Windsor, NJ) was transorally injected into the injured VFs using a 27-gauge needle. Larynges were then harvested at either 1-day or 30-days following injection. To evaluate injury effects, larynges were collected from control rats without VF injury or injection as well as from rats with VF injury alone (no injection treatment). Each experimental group consisted of one male and one female rat.

#### Cell Isolation for Single-cell RNA-seq

Larynges were rinsed with phosphate-buffered saline (PBS, pH=7.4) and incubated in Hank’s Balanced Salt Solution (HBSS, pH=7.4) containing 2mM EDTA for 5 minutes on ice. The mucosa was dissected bilaterally from the VFs. Samples were enzymatically digested in HBSS containing 10mg/mL bovine serum albumin (BSA), 1mg/mL elastase (Worthington, Lakewood, NJ), 2mg/mL dispase II (Sigma-Aldrich, St. Louis, MO), 5mg/mL hyaluronidase (Sigma-Aldrich), 2 mg/mL collagenase (Sigma-Aldrich), and 1 mg/mL DNase I (Sigma-Aldrich).

Digestion was performed sequentially: 10 minutes on ice, 2 minutes at room temperature, and 15 minutes at 37°C. Cells were dissociated by pipetting and filtered through a 40µm mesh filter after dilution with HBSS containing 10mg/mL BSA and 2mM EDTA. Cell suspension was centrifuged to remove the enzymatic solution.

### QUANTIFICATION AND STATISTICAL ANALYSIS

#### Single-cell RNA sequencing methods and analysis

Single-cell RNA sequencing (scRNA-seq) was performed using particle-templated instant partition sequencing (PIP-seq)^8^. Library preparation utilized the PIPseq™ T20 3′ Single Cell RNA Kit v4.0 (Fluent Biosciences, Watertown, MA) following manufacturer protocols. Sequencing was conducted on the NovaSeqX+ platform (Illumina, San Diego, CA) to generate 50bp paired-end reads, which were processed using PIPseeker version 3.0.5 software (Fluent Biosciences). Downstream analysis was performed in R version 4.3.2 using Seurat package version 5.3.0^9,10^. Filtered count matrices generated by PIPseeker at sensitivity level 3 were imported into Seurat and merged across samples. SCTransform normalization was applied with mitochondrial gene percentage as a regression variable. Principal component analysis retained the top 30 components, followed by sample integration using the IntegrateLayers function with HarmonyIntegration method. Subsequent steps included neighbor detection, cluster identification (resolution = 0.2), and UMAP dimensionality reduction. Cluster 16, representing a small population of 46 cells with elevated mitochondrial gene expression, was excluded from further analysis as likely representing low quality cells.

Fibroblast subclustering was conducted by subsetting the data and re-clustering at resolution 0.1. Marker gene identification utilized the Seurat FindMarkers function with the following parameters: recorrect_umi=FALSE, only.pos=FALSE, min.pct=0.2, and logfc.threshold=0.5.

Cell types were annotated through a systematic approach combining computational prediction and manual validation. Cluster-defining marker genes were analyzed using AI-assisted interpretation^11^ and cross-referenced with published cell type databases^12^ and relevant literature to ensure accurate cell type assignment.

Quality control metrics, including the number of genes detected per cell, UMI counts per cell, mitochondrial gene percentage, and doublet detection results were computed for all samples and are presented in Supplemental Figure 1. These metrics confirmed high quality data across all conditions, with consistent distributions of QC parameters^13^, supporting reliability of the dataset for downstream analyses. Cluster 16 was excluded from downstream analysis because it showed high levels of mitochondrial RNA compared to cellular RNA, a sign of damaged or dying cells in which cellular mRNA has been lost or degraded.

To evaluate potential sex-based differences, male and female samples were analyzed separately. UMAP projections and cell-type frequency distributions were compared between sexes across conditions. No significant differences were observed (Supplemental Figure 2). Male and female data were then pooled for all downstream analyses.

Analysis of differentially expressed gene (DEGs) was performed using the Seurat FindMarkers function to compare gene expression between conditions within each major cell cluster and fibroblast subcluster. For injury-related comparisons, DEGs were identified between non-injured and day 7 post-injury samples. For GC treatment comparisons, DEGs for fibroblast subclusters were identified between each GC-treated condition (Dex, Pred, TA) and saline-treated controls at the Day 8 time point. Genes with adjusted p-value < 0.05 and |log FC| > 0.5 were considered significant.

Cell–cell communication analysis was performed using CellPhoneDB (version 5.0.1) to predict ligand–receptor interactions across select cell populations^14^. This analysis was conducted on fibroblast (cluster 1) and activated macrophage (cluster 4) interactions. Significant interactions (p-value < 0.05) were compared across injury and GC treatment conditions to identify treatment-specific alterations in predicted signaling networks focusing on fibroblast–macrophage interactions given their importance in wound healing responses.

## RESOURCE AVAILABILITY

### Lead contact

Information and requests for resources should be directed to and will be fulfilled by the lead contact, Michael Garabedian

### Materials availability

This study did not generate new unique reagents and all materials in this study are commercially available.

### Data availability

Single cell RNA sequencing datasets have been deposited in GEO: accession number: GSE323358. This paper does not report any original code.

## RESULTS

### Single-Cell Transcriptomic Profiling Reveals the Cellular Landscape of the Rat Vocal Fold

To systematically characterize the cellular landscape of the rat vocal (VF) fold during homeostasis, injury, and glucocorticoid treatment, we designed a comprehensive single-cell RNA sequencing (scRNA-seq) study from adult Sprague–Dawley rats using particle-templated instant partition sequencing (PIP-seq) encompassing ten experimental conditions. These conditions include: 1) non-injured control VFs; 2) VFs harvested 7 days post-injury (no treatment); 3–6) injured VFs treated with saline, dexamethasone (Dex), methylprednisolone (Pred), or triamcinolone acetonide (TA) and harvested at Day 8 post-injury (1 day post-GC injection), representing acute GC effects; and (7–10) the same four treatment groups harvested at Day 37 post-injury (30 days post-GC injection), representing late-stage repair. Each group consisted of one male and one female rat (n = 2 animals per group), yielding approximately 15,000–26,000 single-cell transcriptomes per condition and a total of approximately 194,000 cells across the study (Supplemental Figure 1). The experimental timeline and treatment arms are depicted in Figure 1A. The rat model of VF injury is well suited for this project because it is highly sensitive to detecting inflammation, fibrosis, and treatment-induced tissue resolution^15,16^.

**Figure 1.**
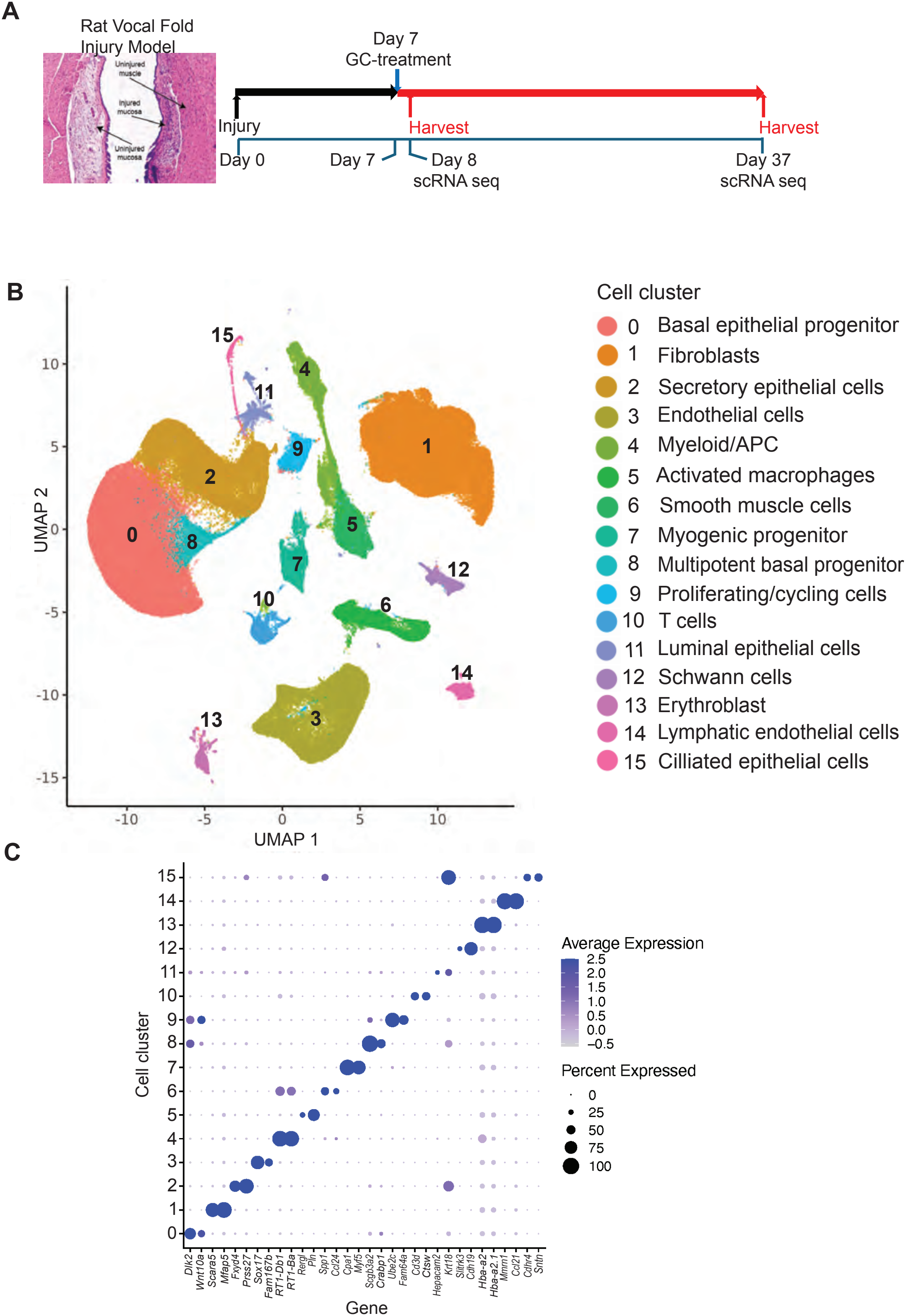
Single-cell RNA sequencing defines the cellular composition of the rat vocal fold. A) Study design. Adult rat vocal folds (VFs) were collected from uninjured animals or from animals after VF injury and treatment with saline, dexamethasone (Dex), prednisone (Pred), or triamcinolone acetonide (TA). Tissues were harvested either at Day 8 after injury (1 day after treatment, representing the early healing response) or at Day 37 (30 days after treatment, representing later stage repair). Each group included one male and one female rat (n = 2/group), generating approximately 15,000–26,000 cells per condition and ∼194,000 cells in total. B) UMAP of integrated scRNA-seq data from all treatment groups identified 16 transcriptionally distinct cell populations representing epithelial, stromal, vascular, immune, neural, and hematopoietic lineages, including basal and luminal epithelial cells, fibroblasts, endothelial and lymphatic endothelial cells, myeloid/APC populations, activated macrophages, T cells, Schwann cells, smooth muscle cells, myogenic progenitors, and other less abundant cell types. C) Bubble plot showing marker genes used to identify each cell population. Larger dots indicate that a greater percentage of cells in the cluster express the gene, while darker colors indicate higher average expression.

Following data processing and quality control, single-cell transcriptomes from all 10 treatment groups were retained for analysis. UMAP clustering identified 16 transcriptionally distinct cell populations across (clusters 0–15) (Figure 1B). Separate analysis of male and female samples demonstrated highly concordant cluster organization and cell-type distributions between sexes (Supplemental Figure 2). Minor differences observed between males and females were comparable to the variability observed among samples within the same sex, supporting the pooling of datasets for subsequent analyses. Because no major sex-specific differences were identified, male and female datasets were combined to increase statistical power for downstream analyses.

Cluster identities were assigned based on the expression of established lineage-specific marker genes (Figure 1C; see Supplemental Table 1 for complete lists of genes defining each cell cluster complete lists of marker genes defining cell clusters). Cluster 0 was annotated as basal epithelial progenitors based on expression of *Dlk2* and *Wnt10a*, together with canonical basal epithelial markers including *Krt5*, *Krt14*, *Col17a1*, *Lamb3*, and *Tp63*. Cluster 1 represented fibroblasts expressing *Scara5* and *Mfap5*, as well as extracellular matrix-associated genes such as *Col1a1*, *Dcn*, and *Postn*, consistent with lamina propria fibroblasts and activated matrix-remodeling populations. Cluster 2 corresponded to secretory epithelial cells marked by *Fxyd4* and *Prss27*, while also expressing epithelial differentiation markers associated with mucosal secretory function. Cluster 3 was identified as endothelial cells based on expression of *Sox17* and *Fam167b*, together with vascular markers including *Pecam1* and *Cdh5*.

Immune populations included cluster 4, corresponding to myeloid/APC cells expressing *RT1-Db1* and *RT1-Ba*, consistent with antigen presentation functions, and cluster 5, representing activated macrophages marked by *Rergl* and *Pln*. Both immune clusters also expressed canonical macrophage/monocyte-associated genes including *Adgre1*, *Cd14*, *C1qa*, and *Lyz2*. Cluster 6 was annotated as smooth muscle cells based on expression of *Spp1* and *Ccl24*, together with contractile markers *Tagln* and *Acta2*. Cluster 7 represented myogenic progenitors expressing *Cpa1* and *Myf5*, indicative of muscle lineage commitment and regenerative potential. Cluster 8 corresponded to multipotent basal progenitor cells marked by *Scgb3a2* and *Crab1* and expressed basal epithelial-associated genes including *Krt5* and *Tp63*.

Cluster 9 consisted of proliferating/cycling cells expressing canonical cell-cycle genes *Ube2c* and *Fam64a*, consistent with actively dividing cell populations distributed across multiple lineages. Cluster 10 was identified as T cells based on *Cd3d* expression. Notably, a transcriptionally distinct B-cell population was not identified in the dataset. Additional epithelial and neural populations included cluster 11, corresponding to luminal epithelial cells expressing *Hepacam2* and *Krt18*, and cluster 12, representing Schwann cells marked by *Slitrk3* and *Cdh19*, together with peripheral nerve-associated genes *Sox10*, *Plp1*, and *Mpz*. Cluster 13 was identified as erythroblasts based on high expression of *Hba-a2*. Cluster 14 corresponded to lymphatic endothelial cells expressing *Mmrn1* and *Ccl21*, whereas cluster 15 represented ciliated epithelial cells marked by *Cdhr4* and *Sntn*.

To further validate cluster annotations, we overlaid UMAP feature plots for canonical marker genes associated with a subset of cell populations (Supplemental Figure 3). Expression of *Col1a1* was highly enriched in cluster 1, confirming its identity as the fibroblast population. *Cd14* expression was localized predominantly to clusters 4 and 5, consistent with myeloid cells and activated macrophages, while *Acta2* expression was restricted to cluster 6, validating its annotation as smooth muscle cells. These marker expression patterns independently support the cell-type assignments and confirm that the scRNA-seq dataset captured the major epithelial, stromal, vascular, immune, neural, and hematopoietic cell populations present in the rat VF, providing a comprehensive cellular atlas of VF tissue.

### Comparison of Injured and Non-Injured Vocal Folds

We next characterized the cellular response to VF injury. In this model, adult Sprague–Dawley rats underwent microsurgical removal of the VF epithelium and superficial lamina propria, sparing the thyroarytenoid muscle to mimic clinically relevant iatrogenic injury^7,16^. We collected tissues 7 days post-injury and performed scRNA-seq on the injured tissue^8^. This approach enabled us to create a comprehensive cellular atlas documenting injury-responsive cell types (Figure 2A).

**Figure 2.**
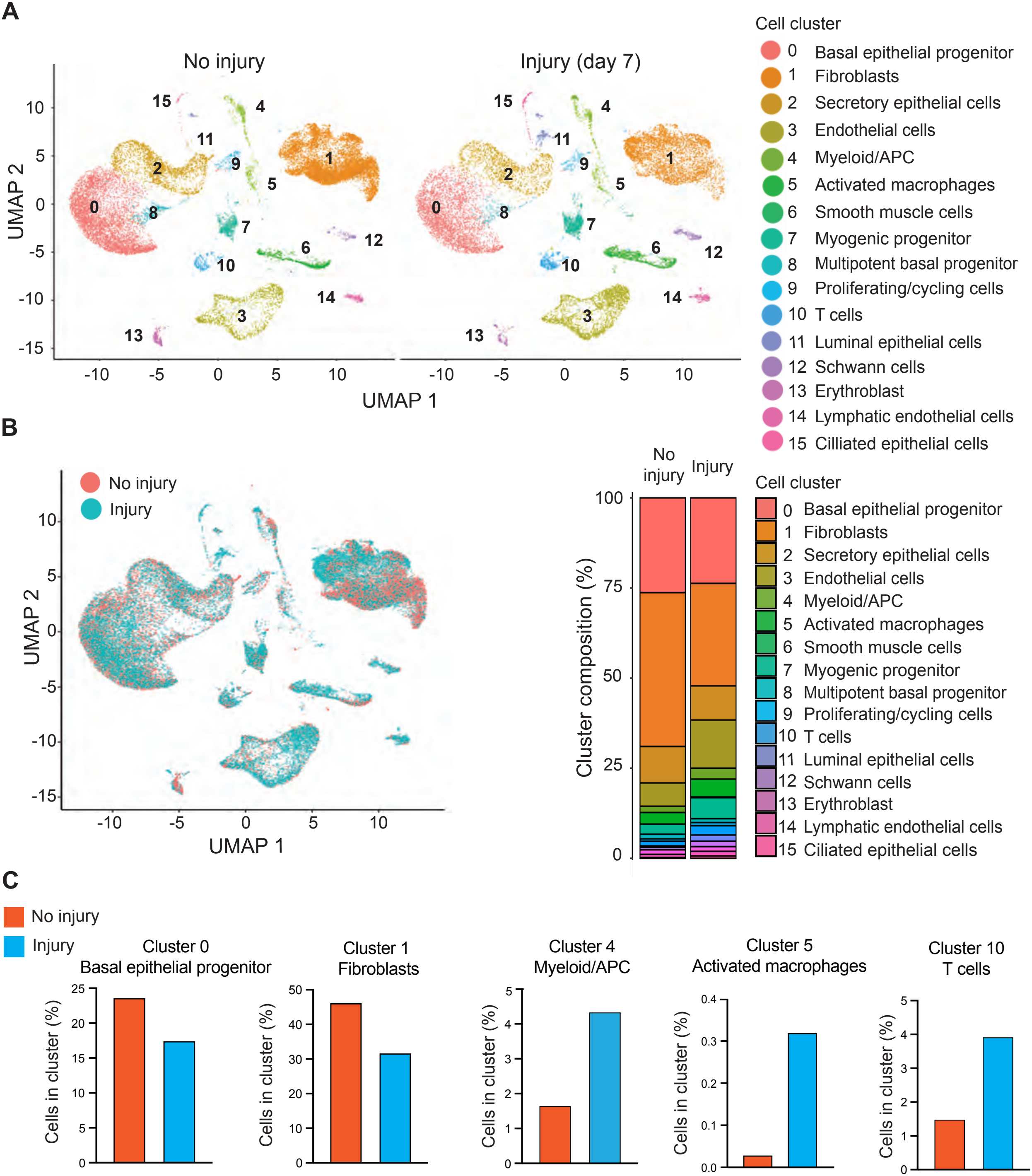
Single-cell atlas of rat vocal fold tissue reveals injury-induced compositional remodeling. A) UMAP plots showing the major cell populations present in uninjured VF and in VF 7 days after injury, colored by annotated cell clusters. Sixteen transcriptionally distinct cell populations were identified, including epithelial, stromal, immune, and endothelial lineages. The same major cell types were present before and after injury, indicating that injury does not create new cell populations but instead changes the relative abundance of existing ones. B) Overlay of cells from uninjured (orange) and injured (blue) VFs on the integrated UMAP. Although the overall cellular landscape remained largely unchanged, injury was associated with a redistribution of cells within several clusters, particularly fibroblasts and immune populations. The stacked bar graph shows the relative contribution of each cell type to the overall tissue composition before and after injury. C) Quantification of selected cell populations shows that injury reduced the proportion of basal epithelial progenitor cells (cluster 0) and fibroblasts (cluster 1), while increasing myeloid/APC cells (cluster 4), activated macrophages (cluster 5), and T cells (cluster 10). These changes are consistent with recruitment of immune cells and activation of tissue repair processes during the early stages of wound healing.

Overlaying single cells from non-injured and injured VFs onto the UMAP projection revealed preservation of the overall cellular architecture, with injury-induced changes in both cellular abundance and transcriptional state (Figure 2B, left panel). Cluster composition was expressed as the relative proportion of cells within each sample, with all clusters normalized to 100% (Figure 2B, right panel). The observed differences reflect changes in relative cellular composition rather than absolute cell numbers; for example, expansion of immune cell populations after injury can reduce the proportional representation of stromal populations independent of changes in their absolute abundance. Basal epithelial progenitor cells and fibroblasts showed reduced relative proportions, consistent with disruption of key structural components following VF injury.

Fibroblast cluster 1, which was transcriptionally compact in non-injured tissue, dispersed widely across the UMAP following injury, diversifying into multiple subpopulations. The immune compartment also expanded robustly, with an increased representation of myeloid/APC (cluster 4), and activated macrophages (cluster 5) as well as T cells (cluster 10) consistent with recruitment to the injury site to support the repair process (Figure 2C). Endothelial cells (cluster 3) were also selectively increased following injury (Figure 2A, B), consistent with activation of vascular remodeling and angiogenic programs that accompany tissue repair. This observation is supported by studies demonstrating tissue injury triggers angiogenic responses and endothelial cell activation during wound healing^17,18^, while the relative abundance of lymphatic endothelial cells (cluster 14) remained stable.

Secretory and multipotent progenitor epithelial populations (clusters 2 and 8) and neural cells (cluster 12) remained largely stable in both abundance and transcriptional identity following injury. No transcriptionally distinct B-cell cluster was detected in either condition. Supplemental Table 2 shows the relative cellular composition within each transcriptionally defined cluster in non-injured and injured vocal folds. These data demonstrate that acute VF injury elicits pronounced stromal and immune remodeling, driven primarily by fibroblast diversification and expansion of myeloid, macrophage and T cell populations, while much of the core epithelial and neurovascular structures remain intact.

To characterize transcriptional changes underlying these compositional shifts, we performed differential gene expression analysis comparing injured and non-injured VF within each major cell cluster and focusing on genes exhibiting at least a twofold increase in expression. The list differentially expressed of genes within each cluster is shown in Supplemental Table 3. To gain biological insight into these changes, differentially expressed genes were analyzed using Enrichr^19^ and the ChEA (ChIP-X Enrichment Analysis)^20^ database to identify enriched transcriptional regulators, and the Molecular Signatures Database (MSigDB)^21^ and Kyoto Encyclopedia of Genes and Genomes (KEGG)^22^ databases to identify biological pathways and signaling networks (Supplemental Table 4). Injury induced marked transcriptional remodeling across multiple cellular compartments, with the most pronounced changes observed in activated macrophages, fibroblasts and myeloid/APC populations, with additional contributions from secretory epithelial and endothelial populations.

Activated macrophages showed the strongest response to injury, with 199 genes increased in expression (33% of expressed genes; avgLog2FC > 1). These genes were associated with inflammatory pathways controlled by CEBPD, a transcription factor that acts as an amplifier of inflammatory responses^23^, as well as programs involved in cell movement and cytoskeletal reorganization, like those observed during EMT, indicating macrophages adopted an active wound healing and tissue repair state. Fibroblasts also showed a strong response to injury, with 123 genes increased in expression (20% of expressed genes). These genes were enriched for SUZ12-associated and EMT-related programs involved in extracellular matrix remodeling, cell migration, and cytoskeletal reorganization, all of which are important for tissue repair. Although SUZ12 is normally part of a protein complex that represses gene expression^24^, the enrichment of SUZ12-associated genes suggests that many of these repair-related genes may be kept in a “poised” state and are rapidly induced following injury to help coordinate the wound healing response^25^.

Myeloid/APCs increased expression of 73 genes (34% of expressed genes), many of which were associated with TCF4 target genes linked to immune cell differentiation and KRAS-related signaling pathway commonly associated with MAPK-mediated inflammatory responses. These findings suggest injury stimulates myeloid/APCs to adopt an activated wound healing phenotype characterized by increased antigen presentation, cytokine signaling, and coordination of inflammatory responses necessary for tissue repair.

Secretory epithelial cells and endothelial cells mounted comparatively modest responses, with 34 (8%) and 29 (7%) genes upregulated, respectively. Nevertheless, secretory epithelial cells showed significant enrichment of STAT3-dependent programs and EMT-related pathways, while endothelial cells displayed SUZ12-regulated gene enrichment and N-glycan biosynthesis pathway activation, consistent with vascular remodeling and endothelial adaptation during repair. These findings indicate the early VF injury response is dominated by activated macrophages and fibroblasts, with coordinated contributions from myeloid/APC, epithelial, and endothelial compartments supporting inflammation, matrix remodeling, and tissue regeneration.

### Fibroblast Subclustering Reveals Transcriptionally Distinct States Associated with Injury

To investigate heterogeneity within the fibroblast compartment, we re-clustered all cells from the global fibroblast population (original cluster 1) across injured and non-injured VF samples UMAP projection of the re-integrated dataset revealed four transcriptionally distinct fibroblast subclusters: Chondrogenic Fibroblasts (FB-0), Pi16^+^ Adventitial Fibroblasts (FB-1), Myofibroblast/Contractile Fibroblasts (FB-2), and Smooth Muscle-Associated Fibroblasts (FB-3), with each occupying a defined region of transcriptional space (Figure 3A; Supplemental Table 5 for the complete list of genes defining fibroblast subclusters).

**Figure 3.**
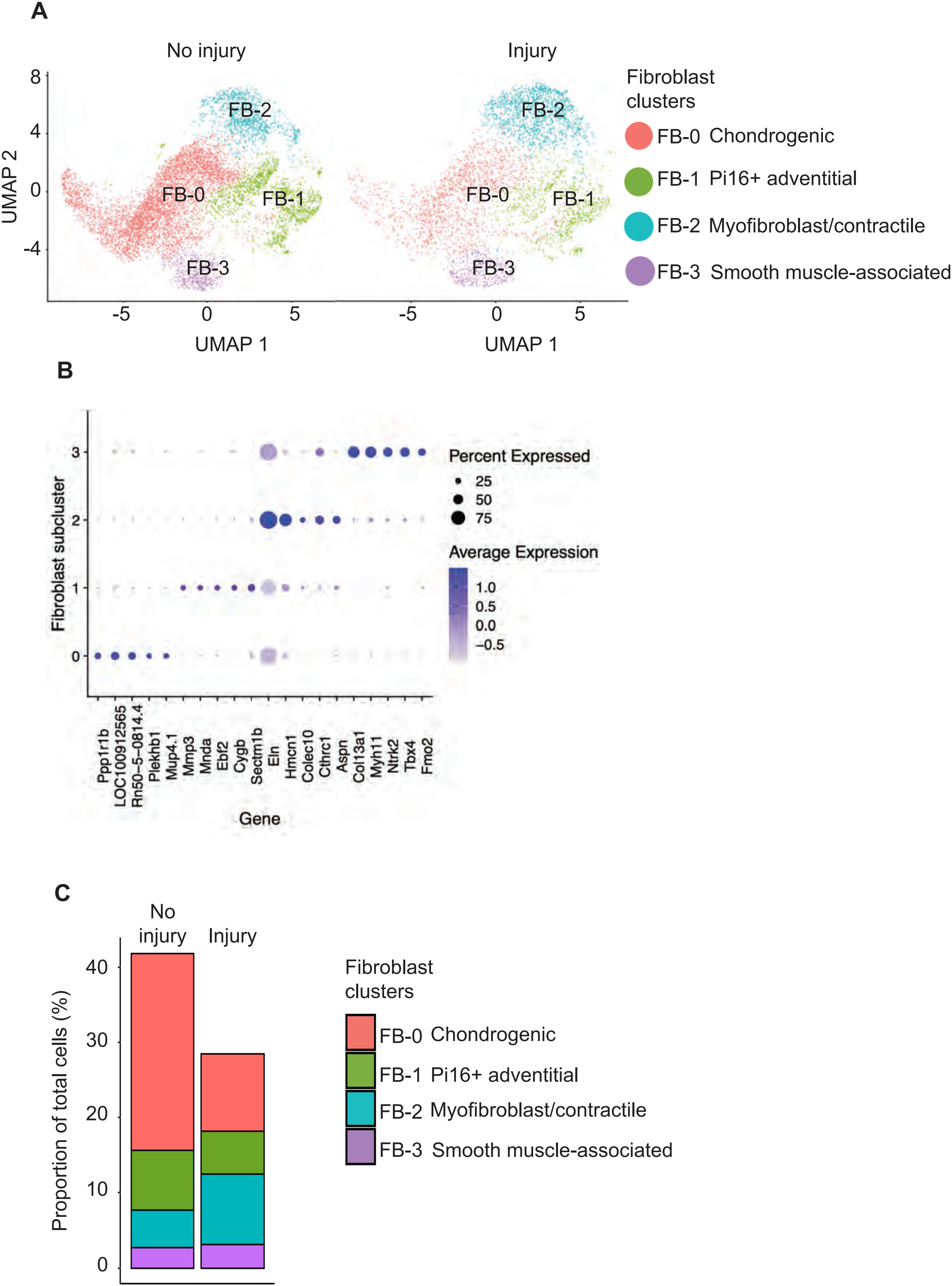
Fibroblast subclustering reveals transcriptionally distinct fibroblast states and redistribution following injury. A) UMAP visualization of all fibroblast cells (from global cluster 1) reclustered across injured and non-injured VFs identifies four transcriptionally distinct fibroblast subclusters (0–3). Each subcluster occupies a discrete region of transcriptional space, reflecting distinct fibroblast states within the lamina propria. B) Bubble plot showing representative marker genes defining each cell cluster, with dot size indicating percent of cells expressing the gene and color intensity representing average expression. C) Proportion of the absolute numbers of cells within each fibroblast subclusters in non-injured versus injured samples. FB-0 is reduced with injury, whereas injured tissues show expansion of FB-2, indicating activation of a myofibroblast program in response to injury.

Cluster identities were assigned based on the expression of established lineage-specific marker genes (Figure 3B)^26^. FB-0 chondrogenic fibroblasts, which were the predominant fibroblast population in non-injured vocal folds, were identified by expression of *Ppp1r1b*, *Rn50-5-0814.4*, and *Plekhb1*, together with genes associated with cartilage-like matrix maintenance and stromal homeostasis, including *Sox9, Matn4, Vcan, Col15a1, Dkk3*, and *Cxcl12*. These features suggest FB-0 cells represent a relatively quiescent, matrix-supportive fibroblast population that likely contributes to maintaining the specialized extracellular matrix and viscoelastic properties of the VF lamina propria required for phonation.

Pi16^+^ adventitial fibroblasts (FB-1) were identified by expression of *Mup4.1, Mmp3, Mnda, Ebf2, and Cygb* (Figure 3B), together with canonical adventitial fibroblast markers *Pi16 and Inmt*. These cells also expressed genes associated with stromal homeostasis and extracellular matrix regulation, including *Dcn, Ogn, Sfrp1, Sfrp2, Igfbp3, and Igfbp5*, as well as matrix-remodeling genes such as *Pcolce, Pcolce2, Adamts1, Adamtsl1, Col4a1, and Timp1*. Expression of immune-related genes including *Il6r, C3, Cfb, Irak3, and Lgals3* suggests a role in coordinating inflammatory responses during tissue repair. These features indicate that FB-1 cells represent a fibroblast population that contributes to extracellular matrix maintenance, stromal signaling, and regulation of inflammation during vocal fold healing^27^.

Myofibroblast/Contractile fibroblasts (FB-2) were identified by expression of *Sectm1b, Eln, Hmcn1, and Colec10* (Figure 3B), alongside a broader transcriptional profile consistent with active wound response. Canonical contractile genes *Tagln, Acta2, and Cald1* were co-expressed with matrix deposition genes *Col1a1, Fn1, and Postn,* and TGF-β–responsive profibrotic genes *Ctgf, Nox4, and Pmepa1*. Matrix-remodeling genes *Mmp14, Adamts2, and Lox* further support active extracellular matrix reorganization and collagen crosslinking. These findings identify these fibroblasts as a wound-activated, profibrotic population likely contributing to scar formation and tissue stiffening following injury^28^.

Smooth muscle-associated fibroblasts (FB-3) were identified by expression of *Col13a1, Myh11, Ntrk2, Tbx4, Fmo2, Aspn, and Cthrc1* (Figure 3B), together with additional genes associated with vascular smooth muscle and perivascular support cells, including *Cacna1c, Sgcd, Col14a1, and Efemp1*. These features suggest FB-3 cells are closely associated with blood vessels and may contribute to vascular support and extracellular matrix organization. Unlike FB-2 myofibroblasts, FB-3 cells showed little expression of the profibrotic genes *Tagln, Acta2*, and *Ctgf*, indicating that they represent a distinct fibroblast population that is not primarily involved in scar formation.

To determine how fibroblast populations changed following injury, we quantified the absolute number of cells within each fibroblast subcluster, enabling comparisons of fibroblast abundance across conditions (Figure 3C). In non-injured vocal folds, fibroblasts were predominantly FB-0 chondrogenic fibroblasts. Following injury, the proportions of FB-0 and FB-1 (Pi16 adventitial fibroblasts) decreased, while FB-2 myofibroblasts increased, consistent with activation of wound healing and tissue repair processes. In contrast, FB-3 smooth muscle-associated fibroblasts showed relatively little change. These findings show vocal fold injury changes both the abundance and composition of fibroblast populations, with a shift from structural, quiescent fibroblast states toward activated, contractile, and remodeling phenotypes.

### Acute glucocorticoid treatment induces a hierarchical remodeling of tissue composition following vocal fold injury

Because injection of GCs into the VFs is widely used in the clinic to reduce inflammation and limit fibrosis following VF injury, we sought to define how individual clinically used GCs differentially modulate tissue composition in the injured VF. To this end, we compared scRNA-seq profiles of rat VFs one day after treatment with Dex, Pred, or TA each administered at 7 days post-injury, representing acute VF tissue changes in response to GCs (Figure 4A). The clinically relevant concentrations and injection volumes for each glucocorticoid are described in the Methods section. Integration and clustering of all cells across treatment groups identified 16 major cell types, consistent with prior datasets, including epithelial, fibroblast, endothelial, smooth muscle, and immune populations. Glucocorticoid receptor (*GR; Nr3c1*) transcripts were detected across all cell subclusters, with no major differences in expression levels among treatment groups (Supplemental Figure 4).

**Figure 4.**
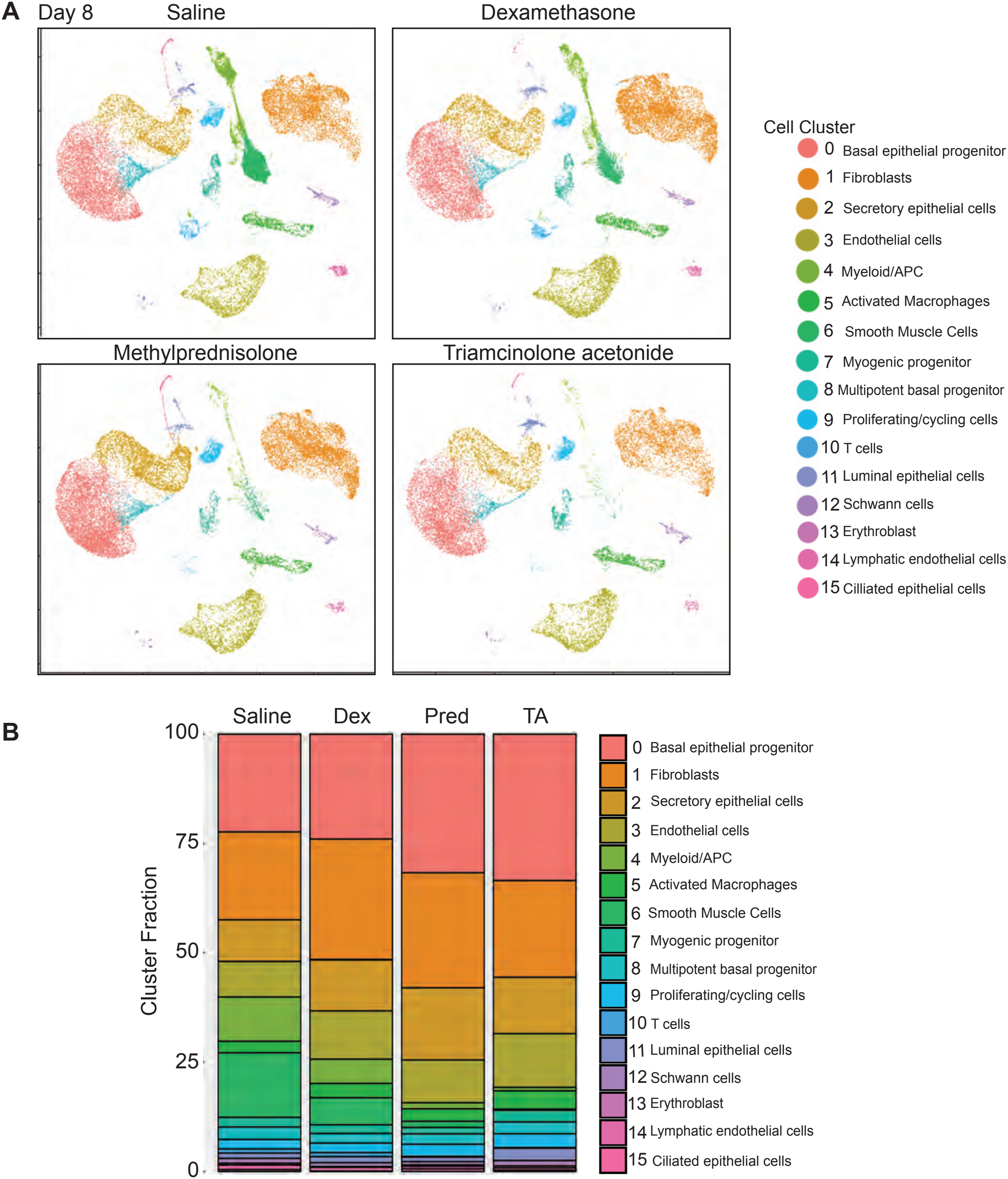
Glucocorticoid treatment promotes resolution of inflammation and restoration of epithelial balance at 8 days post-injury. Adult rats underwent VF injury followed by local administration of saline (vehicle) or one of three glucocorticoids, dexamethasone (Dex), methylprednisolone (Pred), or triamcinolone acetonide (TA), at 7 days post-injury. Tissues were harvested 1 day after GC treatment (day 8 post-injury), representing the early phase of wound healing. A) UMAP projections of all integrated single-cell transcriptomes show 16 transcriptionally distinct clusters. B) Relative abundance of each cell type across treatment groups at day 8.

Cell-type frequencies across the 16 clusters were quantified and compared across treatment groups, revealing treatment-specific differences in cellular composition relative to saline-treated injured controls (Figure 4B). Supplemental Table 6 shows cluster composition expressed as the relative proportion of cells within each sample, with all clusters normalized to 100%. Among epithelial populations, basal epithelial progenitors increased modestly with Dex (23.8%) compared to saline (22.4%), whereas more pronounced expansions were observed following Pred (31.8%) and TA (33.3%). Secretory epithelial cells were similarly expanded by GC treatment, with substantial increases following Pred (16.5%) and TA (12.3%), while Dex produced only a minor change (11.3%) relative to saline (9.5%). Luminal epithelial cells remained a minor population in saline-treated tissue (1.2%) and were selectively increased by Pred (2.8%), while showing minimal change with Dex (1.4%) and a reduction following TA (0.47%).

More modest changes were observed within the fibroblast compartment (cluster 1). Fibroblasts accounted for 20.1% of cells in saline-treated injured tissue and increased following Dex (27.4%) and Pred (26.1%), while remaining closer to saline levels after TA treatment (22.2%). In contrast to these relatively limited stromal shifts, the myeloid/APC population (Cluster 4) was robustly and progressively depleted by GC treatment, declining from 10.1% in saline-treated tissue to 5.7% with Dex, 1.4% with Pred, and 0.8% following TA, revealing a clear hierarchy of GC-mediated suppression of inflammatory myeloid populations.

The endothelial cell compartment (cluster 3) remained relatively stable across conditions, while lymphatic endothelial cell population was reduced from 1.1% in saline treated tissue to 0.08% with Dex, 0.59% with Pred, and 0.54% with TA. T cells (cluster 10) increased from 0.09% in saline-treated tissue to 0.99% with Dex and remained low with Pred (0.15%) and TA (0.12%). Supplemental Table 6 shows the relative abundance of cell clusters within each sample, normalized to 100%.

These data demonstrate individual GCs induce distinct early remodeling effects on post-injury VF tissue composition, characterized by a GC hierarchy of robust suppression of the myeloid compartment, more modest changes in fibroblasts and differential expansion of epithelial progenitor populations in the acute setting.

To determine how GCs influence fibroblast heterogeneity during the early stages of VF wound healing, we reanalyzed fibroblast populations from injured vocal folds treated with saline, Dex, TA, or Pred at day 8 post-injury (1-day post-GC injection). All fibroblasts were projected onto the previously defined UMAP of fibroblast subclusters 0-3, enabling comparison of treatment-specific distribution patterns across transcriptionally distinct fibroblast states (Figure 5A).

**Figure 5.**
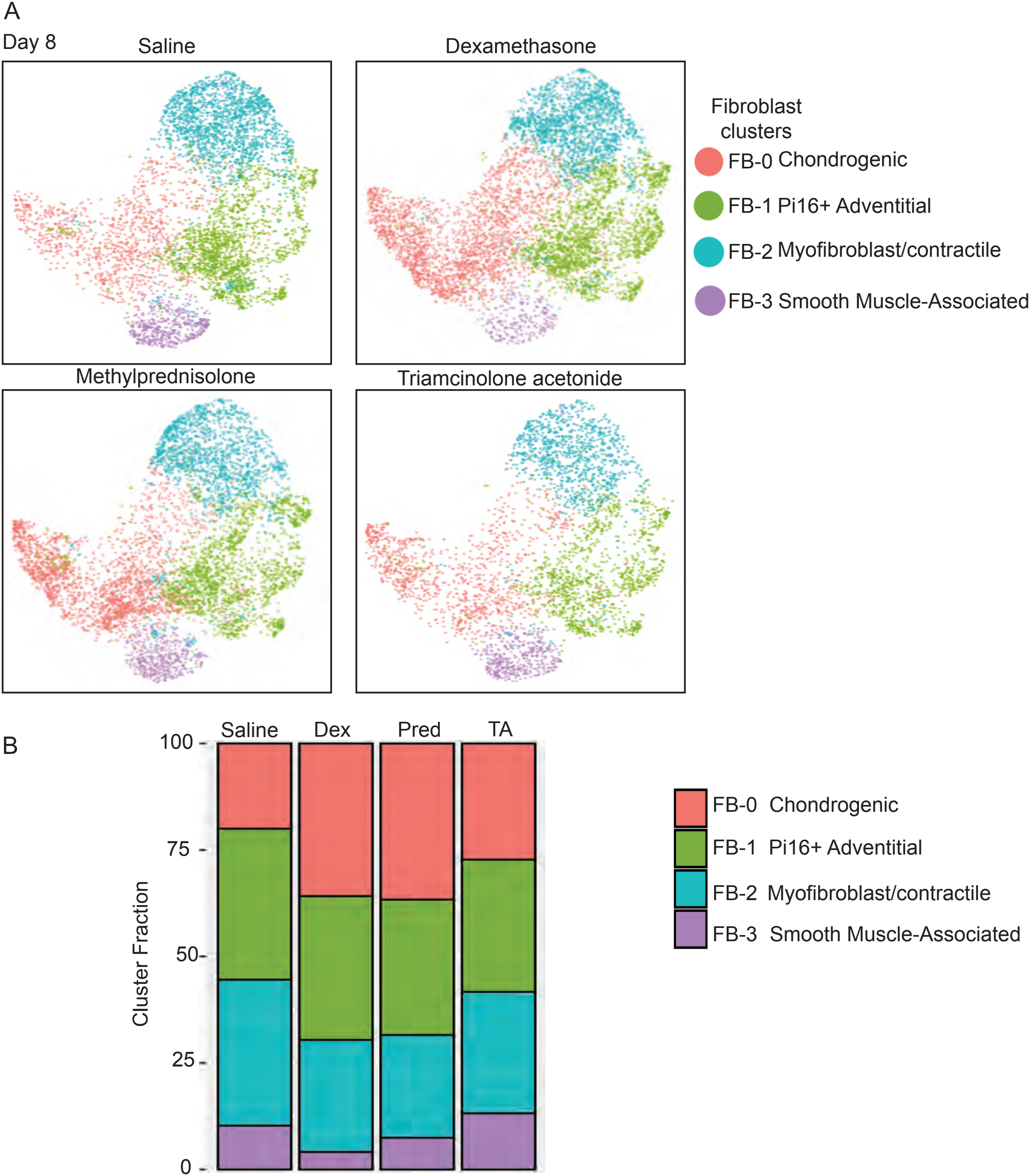
Glucocorticoids differentially modulate fibroblast state composition after acute GC treatment. A) UMAPs of fibroblast populations at Day 8 post-injury under saline, dexamethasone (Dex), methylprednisolone (Pred), or triamcinolone acetonide (TA) treatment, colored by fibroblast state (FB-0 chondrogenic-like, FB-1 Pi16^+^ adventitial, FB-2 myofibroblast/contractile, FB-3 smooth muscle-associated). B) Bar plots showing fibroblast fractions for each condition.

Saline-treated samples were predominantly composed of FB-1 (Pi16^+^ adventitial) and FB-2 (myofibroblast/contractile) subclusters, consistent with an active wound-healing response in the absence of pharmacologic intervention. In contrast, GC treatment shifted fibroblast composition away from activated FB-2 states and toward enrichment of the chondrogenic-like, matrix-producing FB-0 population, indicative of partial restoration toward a homeostatic stromal environment.

Analysis of fibroblast subcluster composition at Day 8 revealed distinct GC-specific effects (Figure 5B). Each GC reduced the relative proportion of FB-2 myofibroblasts and increased the proportion of FB-0 chondrogenic-like fibroblasts compared with saline, consistent with a shift toward restoration of stromal homeostasis. Dex- and Pred-treated samples showed the greatest enrichment of the chondrogenic-like FB-0 population, accompanied by a reduction in the activated FB-2 myofibroblast subcluster relative to saline controls. In contrast, TA-treated samples exhibited a lower proportion of FB-0 fibroblasts with relative persistence of FB-2 and FB-3 populations compared with Dex and Pred, suggesting less pronounced suppression of contractile fibroblast programs at this early time point.

Differential gene expression analysis between GC-treated and saline-treated samples at Day 8 revealed treatment-specific transcriptional programs. Within the fibroblasts subclusters, Dex and Pred upregulated genes associated with extracellular matrix homeostasis, while TA more strongly suppressed inflammatory and pro-fibrotic gene signatures (Supplemental Table 7). These findings complement the compositional analyses and provide transcriptional evidence for the distinct mechanisms by which each GC modulates the wound-healing response.

### Glucocorticoid Treatment Reshapes the Cellular Landscape During Late Stage Vocal Fold Repair

To define the long-term cellular consequences of GC treatment following VF injury, we performed scRNA-seq of rat VFs harvested 37 days after injury and 30 days after local administration of saline, Dex, Pred, or TA (Figure 6A). We selected day 8 and day 37 post-injury as representative of early and late phases of the wound healing process to capture acute and sustained effects of GC action.

**Figure 6.**
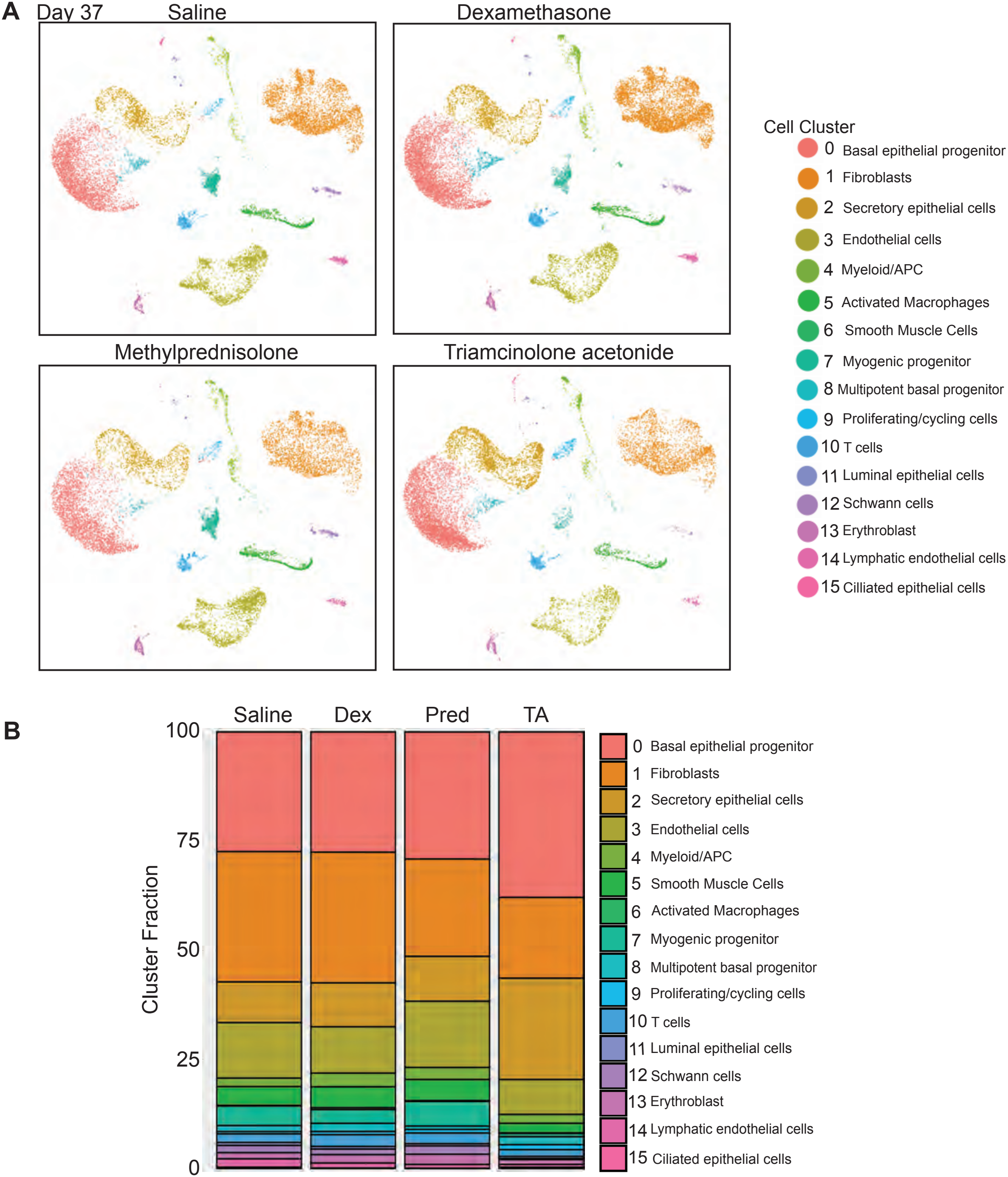
Late stage cellular remodeling following GC treatment after vocal fold injury. A) UMAP projections of all major cell populations at Day 37 under saline, Dex, Pred or TA colored by cell type. B) Bar plots showing relative abundance of each major cell type across treatment groups at Day 37. Saline-treated VFs remain enriched in fibroblast and immune clusters, indicating persistent activation. GC treatment, most notably TA, reduces fibroblast (clusters 1) and macrophage/monocyte (clusters 4 and 5) populations while restoring epithelial clusters (0, 2, 8). Dex and Pred show partial normalization. Endothelial (cluster 3), smooth-muscle (cluster 5), and Schwann-cell (cluster 12) populations remain stable, indicating preservation of vascular and neural integrity.

UMAP visualization at Day 37 demonstrated preservation of all major cell identities across treatment groups, indicating GC exposure did not induce novel cell states at this late post-injury time point, but instead altered the relative abundance of established populations (Figure 6B). Quantitative analysis of cluster fractions revealed pronounced, GC-specific differences in tissue composition (Figure 6B; Supplemental Table 6). Dex treatment resulted in a modest increase in the proportion of fibroblasts (cluster 1) relative to saline (30.2% Dex vs 27.2% for saline), while basal epithelial progenitor cells (cluster 0), endothelial (cluster 3), and immune populations (cluster 4, 5 monocytes and macrophages, and cluster 10 T cells) remained largely comparable. Pred produced a similar pattern, characterized by maintenance of basal epithelial progenitors and secretory epithelial cell and immune populations, alongside a modest reduction in fibroblast cell representation. Overall, Dex and Pred subtly shifted the epithelial-stromal balance relative to saline while preserving substantial fibroblast and endothelial compartments.

In contrast, TA treatment produced the most pronounced remodeling of the cellular landscape at Day 37, marked by a relative expansion of basal epithelial progenitors and secretory epithelial cells, accompanied by a reduction in fibroblasts, endothelial cells, and activated macrophage populations (Figure 6B; Supplemental Table 6). This indicates that GC-mediated effects at the late stage of the wound healing process are distinct and preferentially target epithelial, stromal, and innate immune cells.

Comparison of treatment groups revealed substantial remodeling of cellular composition relative to day 8, reflecting the transition from inflammation to tissue repair. Saline-treated VFs remained relatively enriched in fibroblast and immune populations at Day 37, consistent with persistent stromal activation and incomplete injury resolution. In contrast, GC-treated samples, particularly samples treated with TA, exhibited enrichment of epithelial compartments together with suppression of fibroblast and activated macrophage populations, indicative of enhanced resolution of injury-associated cellular responses and partial restoration of epithelial–stromal balance.

To determine how GCs influence fibroblast states during late stage VF repair, fibroblast populations from Day 37 samples were projected onto the previously defined fibroblast subcluster UMAP (FB-0 to FB-3) (Figure 7A). TA-treated samples showed the most pronounced redistribution of fibroblast states, with a marked reduction in FB-2 myofibroblasts and relative enrichment of FB-0 chondrogenic-like fibroblasts, consistent with attenuation of persistent contractile programs and a shift toward a more homeostatic stromal phenotype (Figure 7B). Pred-treated samples retained a lower proportion of FB-0 and a higher proportion of FB-2 and FB-3 relative to TA, indicating partial but incomplete resolution of activated fibroblast states. Dex-treated samples displayed an intermediate phenotype, with a modest enrichment of FB-1, consistent with incomplete reversion toward a quiescent fibroblast state.

**Figure 7.**
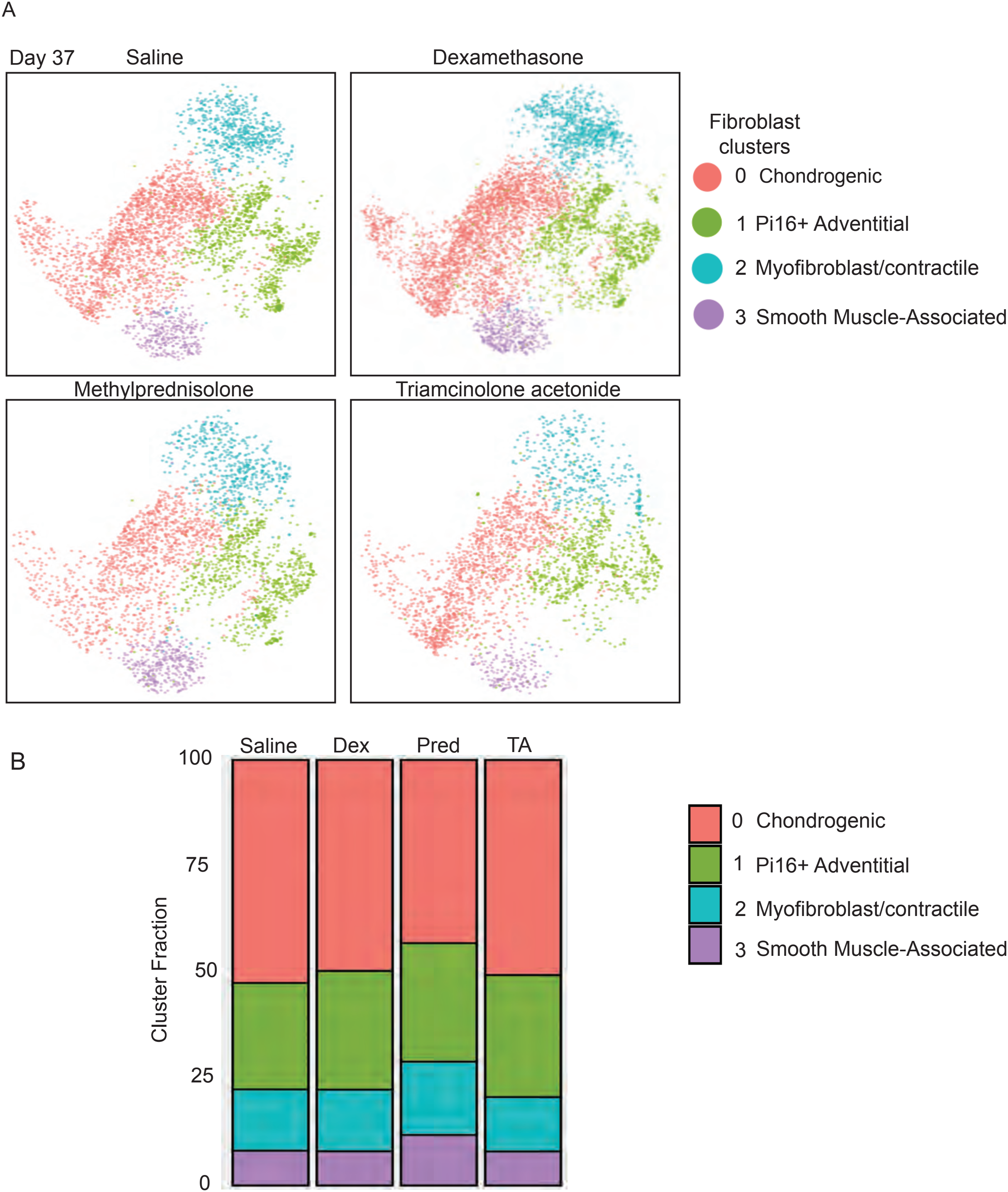
Persistent fibroblast remodeling at late stages following GC treatment. A) UMAP projections of fibroblast populations at Day 37 post-injury under saline, dexamethasone, methylprednisolone, or triamcinolone acetonide treatment, colored by fibroblast state. B) Bar plots showing relative fibroblast state abundance for each condition at Day 37. While all treatments retain a mixture of fibroblast states, TA is associated with a sustained reduction in activated myofibroblast/contractile fibroblasts and relative enrichment of non-contractile fibroblast programs compared with saline, Dex, and Pred, indicating durable modulation of fibroblast fate during late repair.

These data suggest that while all GCs support late-stage tissue recovery by Day 37, TA favors resolution of fibroblast activation and immune persistence, whereas Pred, and to a lesser extent Dex, are associated with sustained stromal and immune representation consistent with a slower or less complete remodeling trajectory

### Injury and GC Treatment Reshape Fibroblast Number and Composition Over Time

To define how injury and GC treatment influence fibroblast dynamics, we quantified absolute fibroblast numbers and subcluster composition across non-injured controls, Day 7 post-injury, and GC-treated conditions at Day 8 and Day 37 (Figure 8). Importantly, analysis of absolute fibroblast numbers revealed compositional changes in fibroblast proportion occurred in the context of incomplete restoration of the fibroblast compartment across all treatment conditions.

**Figure 8.**
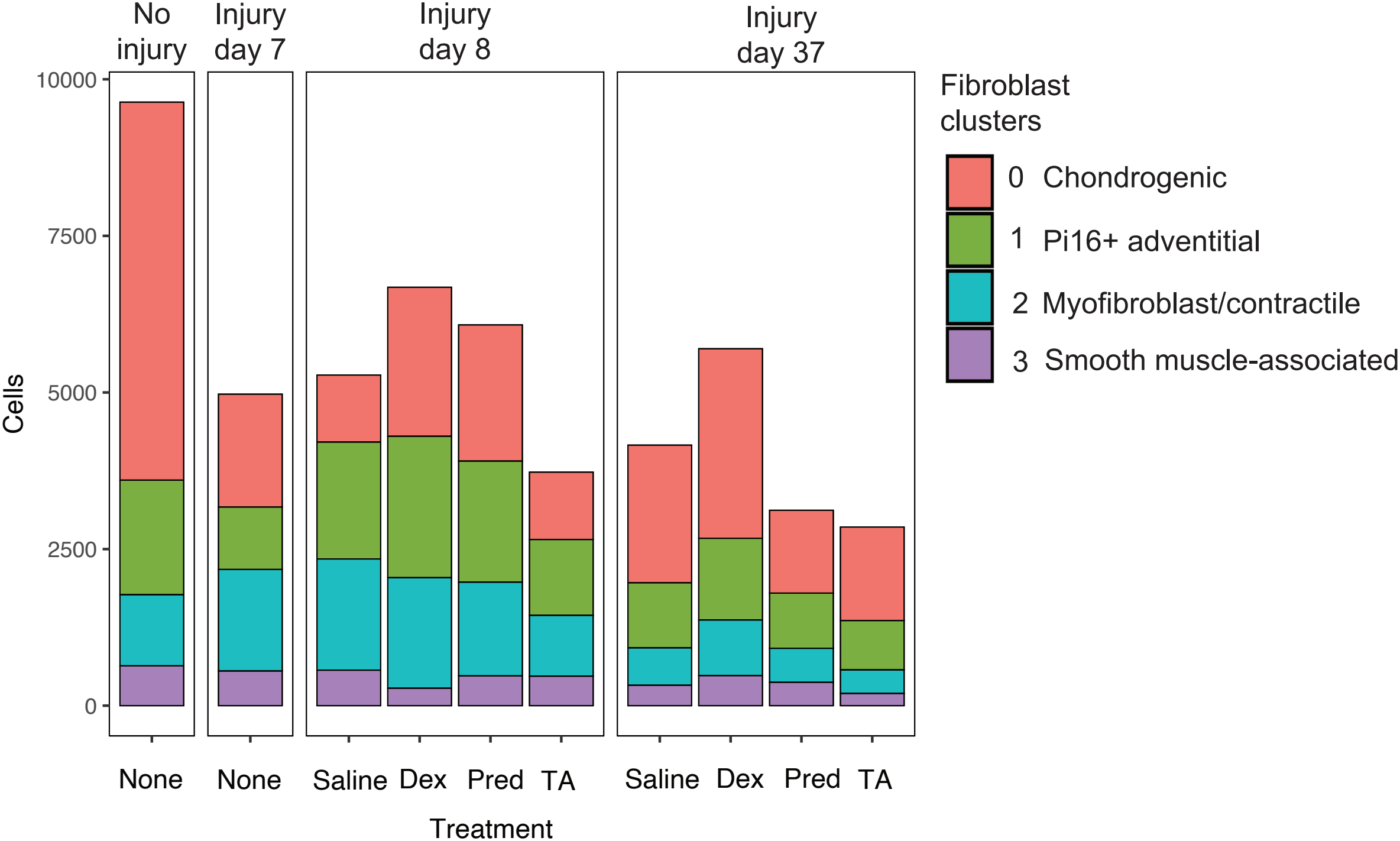
Injury and GC treatment alter absolute fibroblast abundance and composition over time. Stacked bar plots show the absolute number of fibroblasts per subcluster across non-injured controls, injured tissue at Day 7, injured tissue at Day 8, and injured tissue at Day 37 following saline, dexamethasone (Dex), methylprednisolone (Pred), or triamcinolone acetonide (TA) treatment. Injury is associated with an early reduction in total fibroblast numbers and a relative expansion of activated fibroblast states. GC treatment differentially modifies these trajectories. Across all conditions, fibroblast numbers do not fully return to non-injured levels, indicating persistent remodeling of the stromal compartment.

In non-injured VF, fibroblasts were abundant and predominantly composed of a chondrogenic-like program (FB-0), with smaller contributions from adventitial Pi16^+^ fibroblasts (FB-1), myofibroblasts (FB-2), and smooth muscle–associated fibroblasts (FB-3). Acute injury reduced total fibroblast numbers by Day 7, consistent with global contraction of the stromal compartment following tissue damage and was accompanied by relative enrichment of myofibroblast and smooth muscle-associated states, indicative of activation of contractile and extracellular matrix–producing programs during early repair. GC treatment altered these trajectories: at Day 8 post injury (1 day post GC treatment), Dex and Pred partially preserved overall fibroblast abundance relative to saline controls, driven by maintenance or expansion of FB-0 and FB-1 populations while limiting the proportional representation of FB-2 myofibroblasts. In contrast, TA resulted in more pronounced suppression of total fibroblast numbers accompanied by a marked reduction in FB-2 cells, suggesting stronger inhibition of fibroblast activation and persistence rather than selective preservation of homeostatic fibroblast states.

By Day 37 (30 days post GC treatment), fibroblast numbers declined across all conditions and remained below non-injured levels, indicating incomplete restoration of the stromal compartment at later stages of repair. Despite this global reduction, GC-treated tissues continued to exhibit compositional shifts away from pro-fibrotic myofibroblasts and toward chondrogenic-like fibroblast programs. Notably, TA produced the strongest skewing toward FB-0 and away from FB-2, while broadly depleting all fibroblast subsets. Together, these data indicate that, while all GCs promote late-stage tissue repair, they do so through distinct mechanisms: Dex and Pred primarily modulate fibroblast state composition while partially preserving fibroblast abundance, whereas TA enforces a more globally suppressive remodeling environment characterized by both reduced fibroblast numbers and preferential depletion of pro-fibrotic myofibroblasts.

### CellPhoneDB Analysis Reveals Glucocorticoid-Dependent Remodeling of Potential Fibroblast–Macrophage Interactions

To leverage the transcriptomic depth of the scRNA-seq dataset beyond compositional analysis, we performed cell-cell communication analysis using CellPhoneDB to predict ligand-receptor interactions in select cell populations under each experimental condition. We focused our analysis on interactions between fibroblasts (Cluster 1) and activated macrophages (Cluster 4) because these two populations are central regulators of wound healing, inflammation, and fibrosis following VF injury. Fibroblasts are the primary producers of extracellular matrix and profibrotic mediators, whereas activated macrophages orchestrate inflammatory responses, tissue remodeling, and resolution of injury. Communication between these populations is therefore likely to play a key role in determining whether tissue repair progresses toward regenerative healing or persistent fibrosis and scarring. Fibroblasts and activated macrophages also showed marked injury- and glucocorticoid-dependent changes in abundance and transcriptional states, making them informative for understanding how GCs reshape the cellular signaling networks that govern VF repair.

CellPhoneDB analysis revealed extensive fibroblast-to-activated macrophage signaling that was strongest during the acute injury phase (day 8) and markedly diminished by the resolution phase (day 37)(Figure 9). At day 8, saline-treated injured VFs exhibited the most extensive fibroblast–macrophage communication network. Prominent interactions included CSF1–CSF1R and CXCL12–CXCR4 signaling, which promote macrophage recruitment and survival, as well as VEGFA/PGF–NRP2, and multiple extracellular matrix-associated pathways involving collagen and laminin ligands (COL4A1, COL4A5, and LAMA2 signaling through ADGRG6). Additional interactions included prostaglandin E2 (PTGES–PTGER2), C3–C3AR1, LGALS3–MERTK, PI16–TNFRSF21, TGFβ2/3 signaling, and semaphorin-mediated pathways, consistent with active stromal–immune communication during the acute wound-healing response.

**Figure 9.**
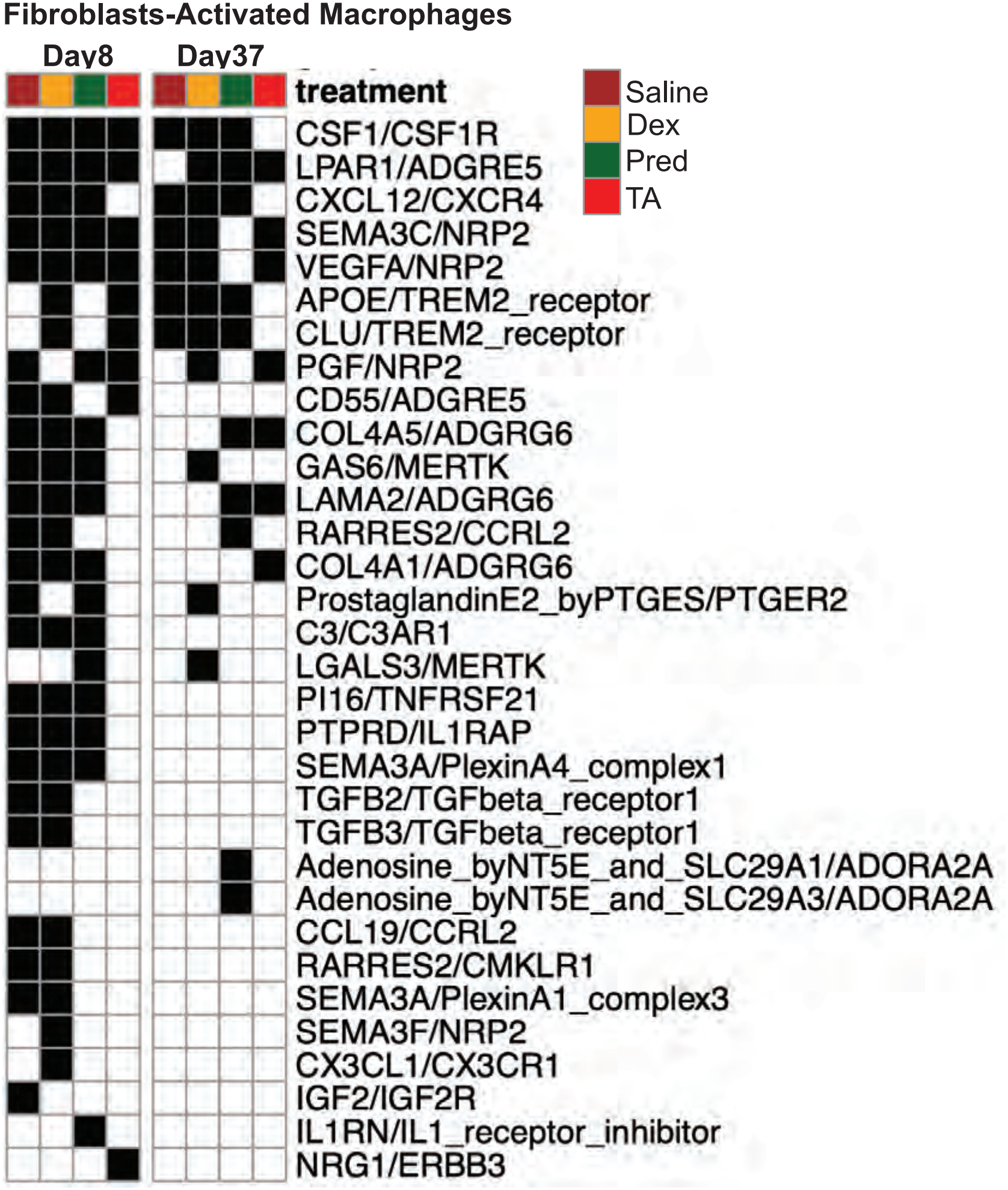
**Cell-cell communications in VF injury and GC treatments**. Significant (*p* value <0.05) ligand-receptor interactions were identified using CellPhoneDB at Day 8 (1 day after treatment) and Day 37 (30 days after treatment) following VF injury and treatment with saline, Dex, Pred, or TA. Rows represent individual ligand–receptor pairs and columns represent treatment groups. Black squares indicate significant predicted interactions, whereas white squares indicate no significant interactions.

GC treatment substantially reduced the complexity of this communication network. Dexamethasone showed only a small change in number of predicted interactions relative to saline, and prednisone decreased the number of predicted interactions relative to saline, whereas TA produced the most pronounced suppression. Chemotactic and macrophage-associated pathways, including CXCL12–CXCR4, CSF1–CSF1R, APOE/CLU–TREM2, and C3–C3AR1 signaling, were diminished following GC treatment. Extracellular matrix-dependent interactions mediated by collagen and laminin ligands were also markedly reduced, indicating attenuation of fibroblast-driven inflammatory and reparative programs.

By Day 37, fibroblast–macrophage communication was markedly diminished in all treatment groups compared with Day 8, reflecting resolution of the acute injury response. Saline-treated animals retained a limited set of interactions involving TGF-β signaling, adenosine receptor pathways, chemokine signaling, and selected extracellular matrix-associated ligands, suggesting persistent stromal–immune crosstalk during late-stage remodeling. In contrast, glucocorticoid-treated groups exhibited very few remaining interactions, with triamcinolone showing the most restricted communication profile. TGF-β-, adenosine-, and matrix-associated signaling pathways were largely absent following GC treatment, consistent with more complete resolution of fibroblast–macrophage communication.

These findings indicate that VF injury induces extensive fibroblast–macrophage communication during the early repair phase. TA produced a persistent reduction in these stromal–immune interactions involved in macrophage recruitment, activation, and fibroblast-mediated matrix remodeling, consistent with more complete resolution of inflammatory signaling and wound healing responses. In contrast, Pred showed intermediate suppression at day 7, whereas Dex retained the largest residual communication network in the early repair phase. By the late stage of wound repair, there was marked reduction in fibroblast-macrophage interactions across conditions. Together with the reduced myofibroblast abundance and improved restoration of epithelial populations observed in our cellular analyses, these findings suggest that TA may be the most effective GC for limiting chronic inflammation and fibrotic remodeling following VF injury, with Pred providing partial benefit and Dex exhibiting slower remodeling and suppression of stromal-immune crosstalk.

## DISCUSSION

This study provides a single-cell framework for understanding how VF injury and GC therapy reshape stromal and immune landscapes during wound healing. By integrating temporal injury models with clinically relevant GCs, our data reveal fibroblast fate decisions and immune resolution are governed not simply by GR expression, which was broadly comparable across cell types, but by ligand-specific GR signaling programs that differentially modulate transcriptional state, cellular persistence, and tissue composition. Beyond compositional analyses, differential gene expression and cell-cell communication analyses reveal treatment-specific transcriptional programs and signaling networks that provide mechanistic context for the divergent cellular outcomes observed with each GC.

Fibroblast subclustering uncovered distinct chondrogenic-like, Pi16^+^ adventitial, myofibroblast, and smooth muscle-associated programs, highlighting the intrinsic heterogeneity of VF stromal cells at homeostasis. These states parallel fibroblast diversity described in other fibrotic tissues^27,29^ and are consistent with recent single-nuclei profiling of healthy human VF^30^, and single-cell analysis of healthy rat VF^31^. Our *in vivo* data extend prior bulk transcriptomic studies by Bretl et al. who demonstrated myofibroblast transition alters ECM-related, cytoskeletal, and receptor signaling pathways in cultured human VF fibroblasts^32^. Our myofibroblast (FB-2) and smooth muscle–associated (FB-3) clusters recapitulate these activated transcriptional signatures *in vivo*, while chondrogenic-like and Pi16 fibroblasts align with homeostatic fibroblast states described in their study. These findings support a model in which VF fibroblasts exist along a spectrum of activation states rather than discrete normal versus scar phenotypes.

Our injury model demonstrates acute VF damage selectively expands contractile and pro-fibrotic fibroblast states while depleting homeostatic chondrogenic-like fibroblasts, underscoring fibroblast plasticity as a central determinant of tissue remodeling and scar formation. This *in vivo* expansion of myofibroblast-like states aligns with transcriptomic signatures identified in TGF-β1 treated VF fibroblasts *in vitro*^32^, reinforcing the relevance of these pathways to VF fibrogenesis while highlighting added complexity introduced by immune and epithelial interactions *in vivo*.

Dex, Pred, and TA elicited divergent cellular outcomes, supporting a model in which ligand-dependent GR conformations engage distinct transcriptional programs^33^. Dex and Pred biased repair toward preservation of homeostatic fibroblast states while limiting, but not fully suppressing, myofibroblast persistence and inflammatory macrophages. In contrast, TA exerted stronger repression of activated fibroblast and myeloid programs, resulting in more complete inflammatory resolution and restoration of epithelial–stromal balance at the later timepoint.

Indeed, TA induced a pronounced epithelial progenitor-dominant composition accompanied by depletion of fibroblasts and inflammatory immune cells, a pattern consistent with tissue regeneration^18^. Enrichment of basal epithelial progenitors and secretory epithelial cells implies sustained epithelial repair capacity, while depletion of fibroblasts and macrophages may limit extracellular matrix deposition and fibrotic persistence. In this context, TA appears to promote re-establishment of epithelial homeostasis while constraining persistent stromal activation. These findings align with emerging models in which prolonged stromal–immune activation reinforces fibrosis, whereas epithelial restoration coupled to immune resolution promotes functional tissue recovery^34–36^. TA appears to shift the injured VF away from a fibrotic trajectory and toward a regenerative landscape, providing a plausible cellular basis for superior long-term therapeutic outcomes.

The translational relevance of these findings is supported by multiple lines of clinical evidence. In clinical studies examining GC injections for VF lesions, the majority (6 out of 9 studies) used TA, putatively reflecting the preference for the long-lasting effect of TA^37,38^. Although this prior work did not directly compare outcomes across GCs, all improved subjective ratings of phonatory function were reported across all studies employing TA. Collectively, these data support the current data. Furthermore, in studies of human hypertrophic scar formation, TA treatment reduced proliferation and migration of human fibroblasts and decreased expression of COL1, COL3, and α-SMA at both RNA and protein levels^39^, consistent with our observation that TA most effectively depleted the activated myofibroblast subcluster (FB-2). Similarly, in human carpal tunnel syndrome subsynovial connective tissue fibroblasts, TA treatment downregulated pro-fibrotic genes including COL1A2, COL3, TGFB1, and VEGFA^40^ further corroborating our transcriptomic findings across species and tissue systems. A single-nuclei RNA sequencing study of healthy human VFs identified fibroblast heterogeneity consistent with the subtypes we describe in the rat^31^, suggesting conservation of stromal organization across species and supporting applicability of our atlas to human VF biology.

Although absolute tissue concentrations of the GCs were not measured, TA is expected to exhibit prolonged tissue retention due to its depot-forming properties compared with Dex and Pred. The distinct chemical structure of TA may stabilize alternative GR conformations that differentially recruit coregulators and drive gene expression programs not elicited by other GCs^33^. Such ligand-specific GR signaling may be particularly consequential in the VF, where tightly regulated stromal–epithelial crosstalk and ECM composition are essential for biomechanical function.

Fibroblast numbers failed to fully return to homeostatic levels across all treatments, even at late time points. This persistent deficit likely reflects a combination of resolution-associated fibroblast clearance, altered extracellular matrix niches, and GC-mediated suppression of proliferative cues, resulting in a stable post-injury remodeling state rather than full cellular reconstitution. This finding suggests recovery of stromal function depends more on fibroblast state and organization than on restoration of absolute fibroblast numbers. Such a set point may be particularly relevant for the VF, where biomechanical performance and pliability are prioritized over absolute cell density.

## Limitations

This study has several limitations. The rat VF injury model may not fully capture the cellular complexity or regenerative constraints of the human VF^30^. Species-specific differences in stromal organization, epithelial differentiation, and immune composition may influence GC responses. However, as discussed above, fibroblast subtypes and transcriptional programs identified in our rat model are consistent with those reported in human VF and other human tissues, supporting the translational relevance of these findings. In addition, our analyses are based on transcriptional states and do not directly assess protein expression, spatial organization, or biomechanical outcomes. Although comprehensive protein level validation (e.g., immunofluorescence or immunohistochemistry) across all conditions and fibroblast subtypes is beyond the scope of this initial atlas study and is constrained by current resource and tissue availability, key findings are independently supported by published experimental studies in human tissues as discussed above. Protein level and tissue level validation of the computationally inferred cell states represents a key priority for future studies. Future studies integrating spatial transcriptomics, proteomics, and functional mechanical assays will be necessary to define how distinct GCs reshape cellular architecture and tissue mechanics. The molecular basis for differential GC effects, including GR cofactor engagement and local pharmacokinetics, remains unresolved and will require additional mechanistic studies.

Regarding sample size, while each experimental group consisted of 2 animals (one male and one female), the unit of observation in scRNA-seq is the individual cell. With approximately 15,000– 26,000 cells per condition (totaling ∼194,000 cells across the study), the dataset provides substantial statistical power for identifying transcriptionally distinct cell populations and compositional differences. This design is consistent with standard practices in the scRNA-seq field, where the depth of cellular profiling per sample compensates for the low number of biological replicates^41^. We confirmed male and female samples showed concordant cluster structure and cell type proportions (Supplemental Figure 2), supporting data pooling. Nonetheless, future studies with larger animal cohorts will be important for confirming the generalizability and reproducibility of these findings, particularly given individual variation among surgeries and animals.

Because wound healing is a continuous process, transient fibroblast states may not be fully captured at the selected time points. Longitudinal lineage-tracing and fate-mapping approaches will be critical to determine whether fibroblast subsets undergo apoptosis, senescence, or phenotypic reversion and why their abundance fails to return to non-injured levels.

Our findings provide mechanistic insight into how injury and pharmacologic GR modulation rewire VF stromal and immune systems *in vivo*. This work advances a precision-medicine framework in which GC selection is informed not solely by anti-inflammatory potency, but by specific desired cellular outcomes balancing inflammation resolution, fibroblast fate, and long-term tissue mechanics to optimize therapeutic strategies that mitigate VF fibrosis and promote functional recovery.

## Acknowledgements

We would like to thank members of the Garabedian and Branski labs for technical advice and helpful comments on the manuscript, and Sofie Delbare for assistance with CellPhoneDB analysis. This work was supported by NIH grants R01 DC017397 (RCB) and DC021054 to (MJG and RCB).

## Declaration of generative AI and AI-assisted technologies in the manuscript preparation process

During the preparation of this work, the authors used ChatGPT-5 and Claude-4.5 to assist with cell cluster annotation by interpreting marker gene expression patterns in conjunction with published cell type databases and relevant scientific literature. The author(s) reviewed and edited the output as needed and take full responsibility for the content of the published article.

## Supplemental Figure Legends

Supplemental Figure 1. **Quality control metrics for single-cell RNA sequencing datasets across VF injury and glucocorticoid treatments.** A) Distribution of detected genes per cell across experimental groups, demonstrating comparable transcript complexity following quality control filtering. B) Distribution of mitochondrial transcript percentages across cells in each condition, used to assess cell quality and exclude low-quality or stressed cells with elevated mitochondrial RNA content. Cluster 16 was excluded due to high percentage of mitochondrial transcripts relative to cellular mRNAs. C) Estimated doublet frequency across cell clusters determined using scDblFinder, showing the number of singlets and predicted doublets retained after filtering. Experimental groups included: non-injured control VFs; VFs harvested 7 days post-injury without treatment; injured VFs treated with saline, dexamethasone (Dex), methylprednisolone (Pred), or triamcinolone acetonide (TA) and harvested at Day 8 post-injury (1 day after glucocorticoid injection) to assess acute glucocorticoid effects; and the same four treatment groups harvested at Day 37 post-injury (30 days after glucocorticoid injection) to assess late-stage tissue repair. D) Cell numbers sequenced per condition and total numbers of cell sequenced. The quality control metrics were robust, supporting the reliability of the dataset for downstream integrative and differential expression analyses.

Supplemental Figure 2. **Concordance between male and female rat VF samples.** A) Side-by-side UMAP projections of male and female rat VF samples demonstrating concordant cluster structure and cell-type proportions between sexes. B) Stacked bar plot showing the relative proportion of each annotated cell cluster as a fraction of total cells recovered from female and male rat VF samples. The distribution of cell types was highly similar between sexes. C) Scatter plot of cell-type abundance per cluster, with the fraction of cells in female rat VF samples on the x-axis and the fraction in male samples on the y-axis; the dashed line denotes the line of identity (y = x). All clusters fall along this diagonal, indicating concordant cell-type representation between sexes across both abundant (e.g., fibroblast, basal epithelial progenitor) and rare populations. The small differences observed between males and females rat VF were comparable in magnitude to the variability observed among treatment groups within the same sex, further supporting the conclusion that combining male and female rat VF datasets is a well-justified approach. Because this analysis revealed no major sex-specific differences, male and female datasets were combined for all subsequent analyses to enhance statistical power.

Supplemental Figure 3. **Validation of major cell populations using canonical marker gene expression.** Feature plots showing the expression of established lineage markers overlaid on the integrated UMAP of VF scRNA-sequencing data. Expression of *Col1a1* was highly enriched within Cluster 1, confirming its identity as the fibroblast population. *Cd14* expression was predominantly localized to Clusters 4 and 5, consistent with myeloid cells and activated macrophages. *Acta2* expression was restricted to Cluster 6, validating its annotation as smooth muscle cells. These marker expression patterns independently support the cell-type assignments.

Supplemental Figure 4. **Broad and comparable glucocorticoid receptor expression across cell populations and conditions.** UMAP feature plots showing expression of *Nr3c1* (glucocorticoid receptor; GR) across all major cell clusters in non-injured tissue, injured tissue at Day 7, and injured tissue at Day 8 following saline, dexamethasone (Dex), methylprednisolone (Pred), or triamcinolone acetonide (TA) treatment. *Nr3c1* is broadly expressed across epithelial, stromal, and immune compartments with no marked treatment-specific enrichment, indicating that differential cellular responses to GCs are not driven by gross differences in GR expression level.

### Supplemental Tables

**Supplemental Table 1.** Complete Lists of Genes Defining Each Cell Cluster

**Supplemental Table 2.** Relative Cellular Composition of Non-Injured and Injured VF

**Supplemental Table 3.** Cluster-Specific Differentially Expressed Genes Between Non-Injured and Injured Vocal Folds

**Supplemental Table 4.** Differential Gene Expression and Pathway Analysis Following Vocal Fold Injury

**Supplemental Table 5.** Complete List of Genes Defining Fibroblast Subclusters

**Supplemental Table 6.** Relative Abundance of Cell Clusters In Glucocorticoid-Treated Vocal Folds

**Supplementary Table 7.** Differentially Expressed Genes Following Glucocorticoid Treatment at Day 8 Post-Injury (1 Day After Treatment)

## Notes

### Competing Interest Statement

The authors have declared no competing interest.

