## Supplemental Figure 1 for "Single-Cell Analysis Reveals Ligand-Specific Glucocorticoid Control of Fibroblast Fate and Immune Resolution During Vocal Fold Repair"

**A**

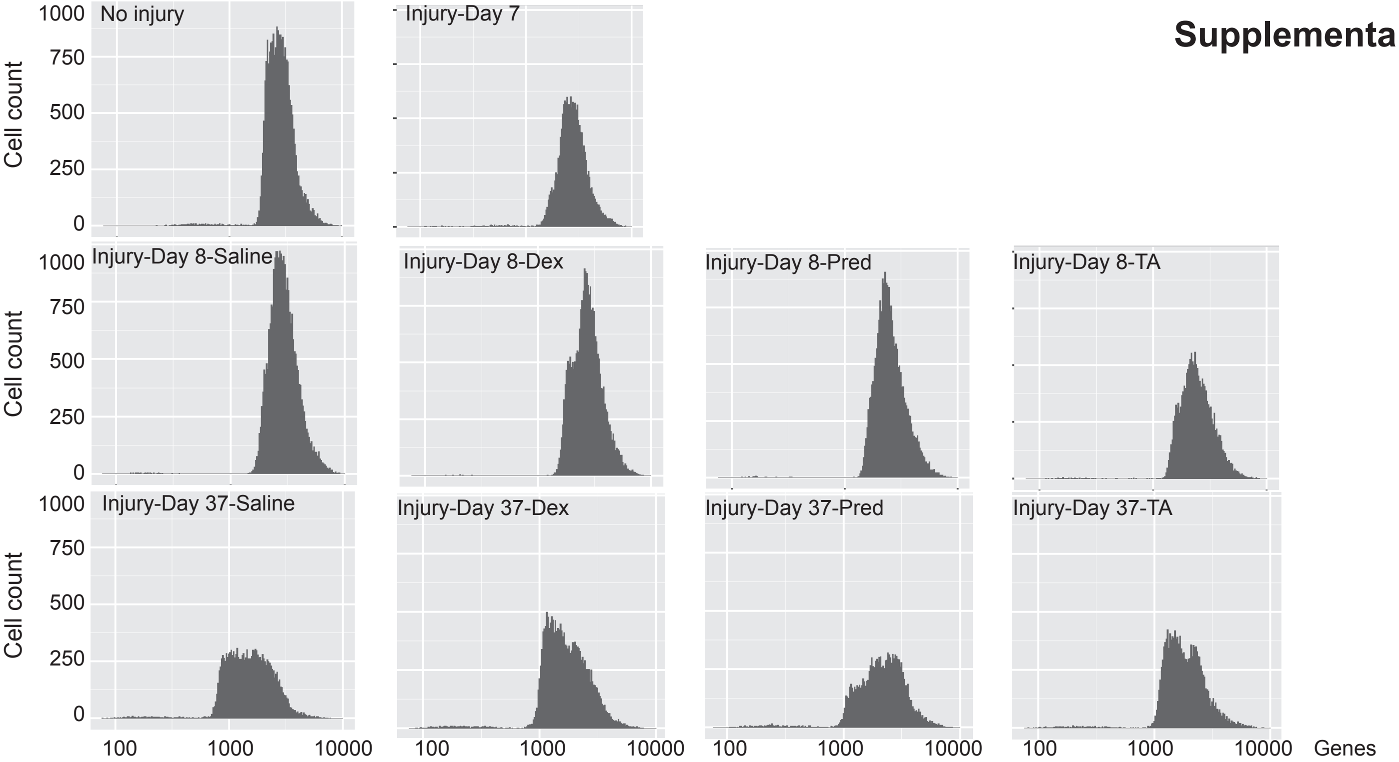


**B**

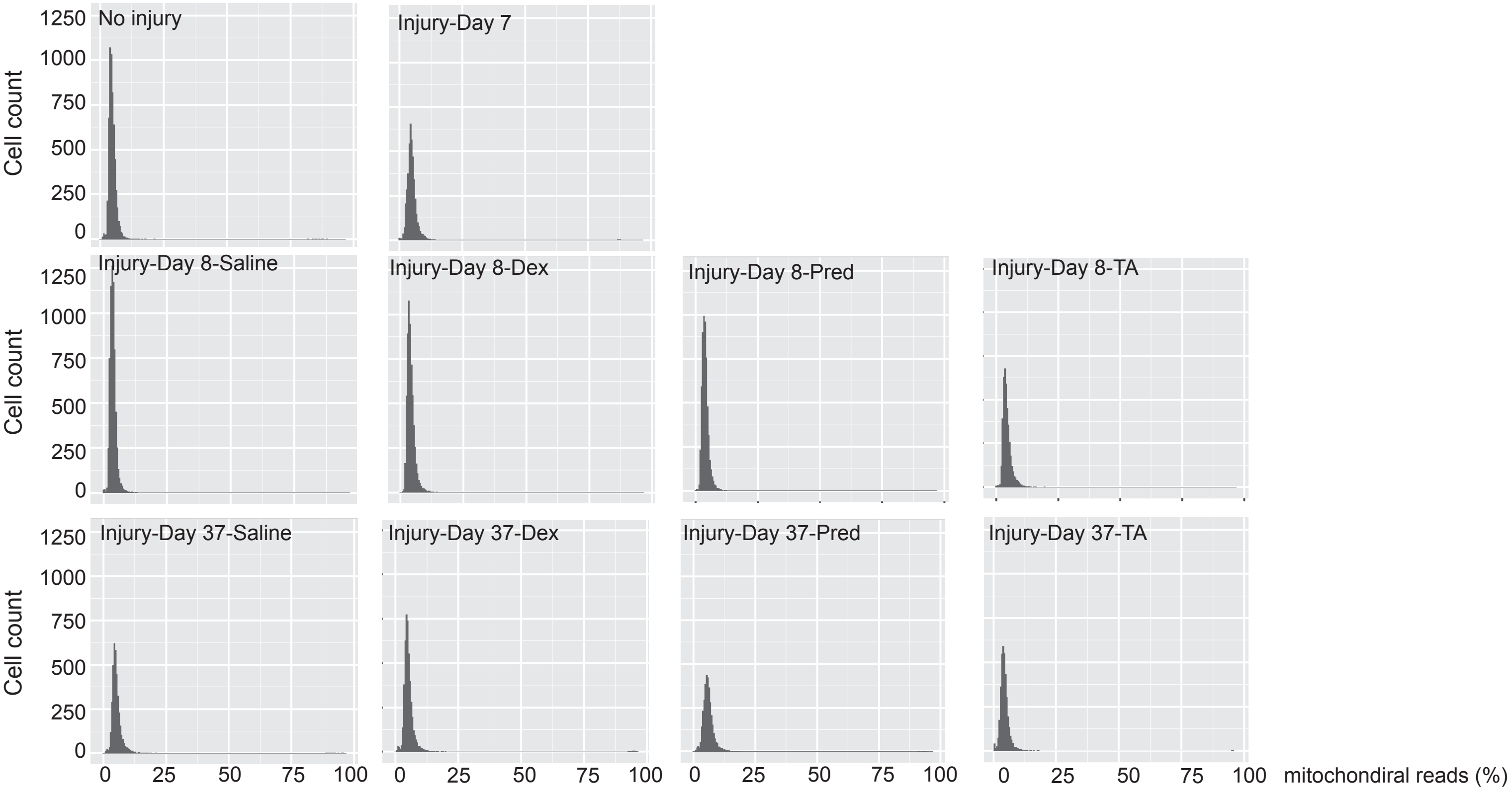


**C**

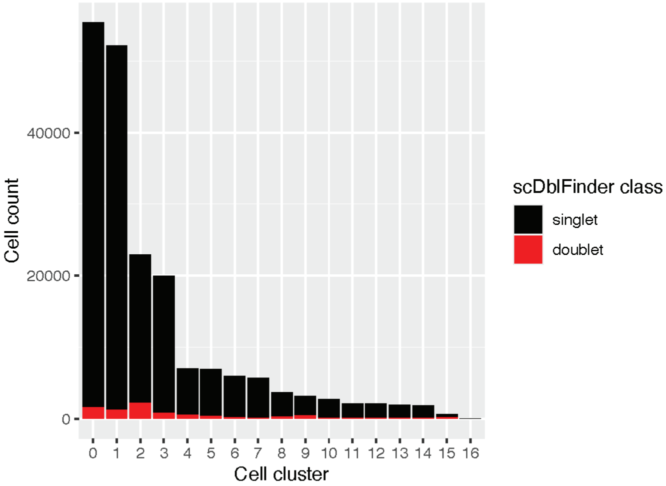


**D**

**Cell numbers seqeuenced per condition**

| Group | # of cells |
| --- | --- |
| No injury | 23,022 |
| Injury day 7 | 17,470 |
| Injury day 8 + Saline | 26,251 |
| Injury day 8 + Dexamethasone | 24,375 |
| Injury day 8 + Methylprednisolone | 23,280 |
| Injury day 8 + Triamcinolone acetonide | 16,766 |
| Injury day 37 + Saline | 15,293 |
| Injury day 37 + Dexamethasone | 18,894 |
| Injury day 37 + Methylprednisolone | 13,958 |
| Injury day 37 + Triamcinolone acetonide | 15,068 |
| total cells sequenced | 194,377 |
