## Supplementary figures and images for "Single-Cell Analysis Reveals Ligand-Specific Glucocorticoid Control of Fibroblast Fate and Immune Resolution During Vocal Fold Repair"

### Supplemental Figure 2

#### Supplemental Figure 2

**A**

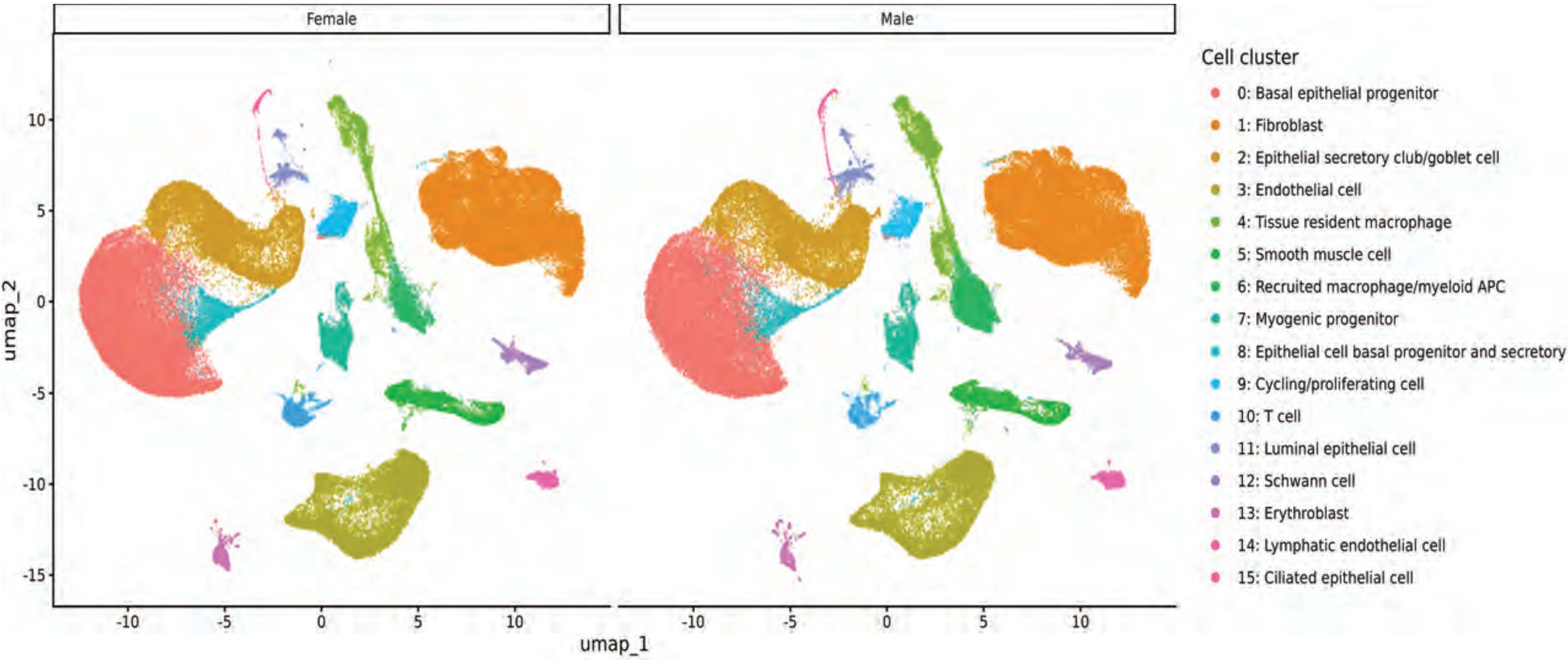



**B**

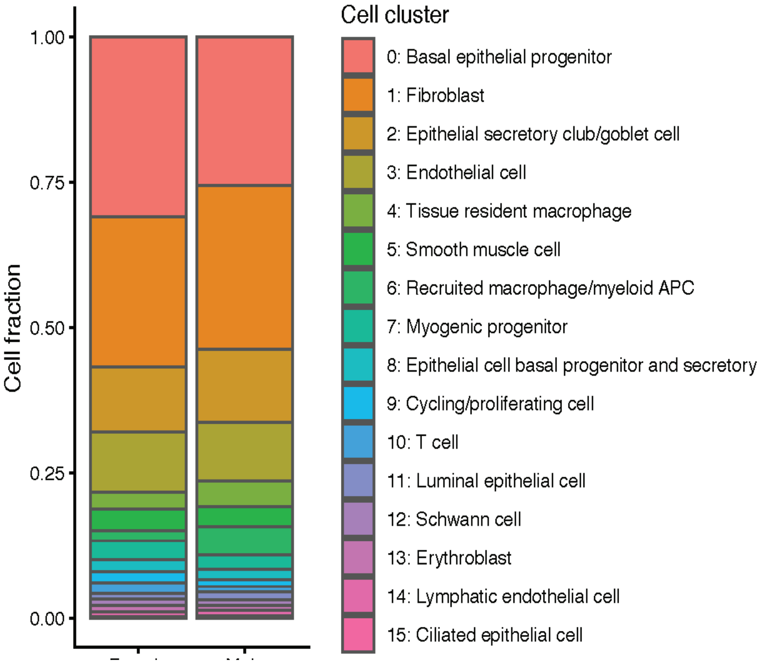



**C**

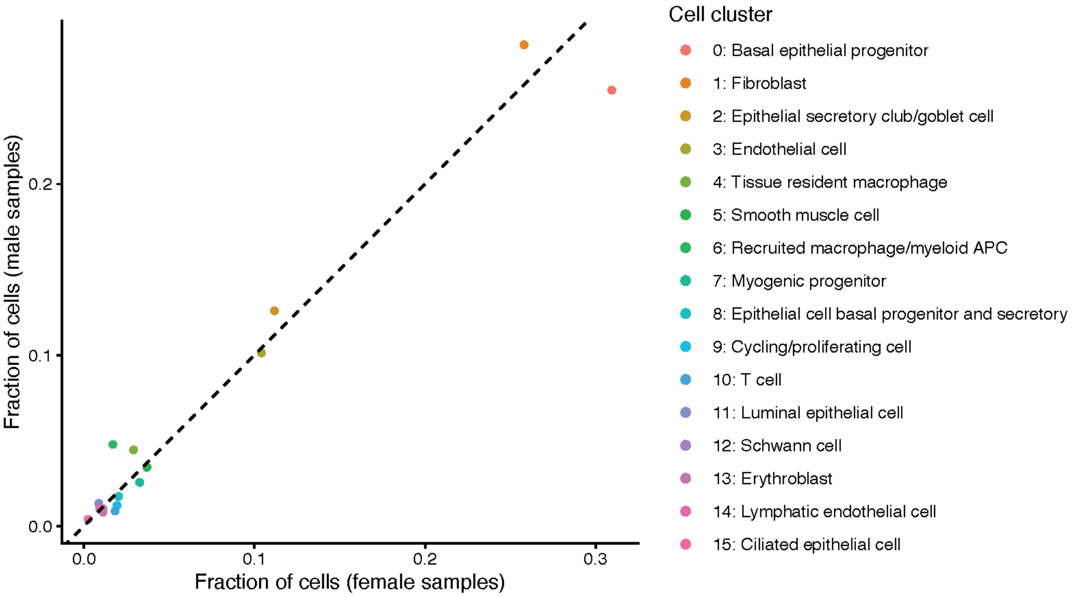

### Supplemental Figure 3

#### Supplemental Figure 3

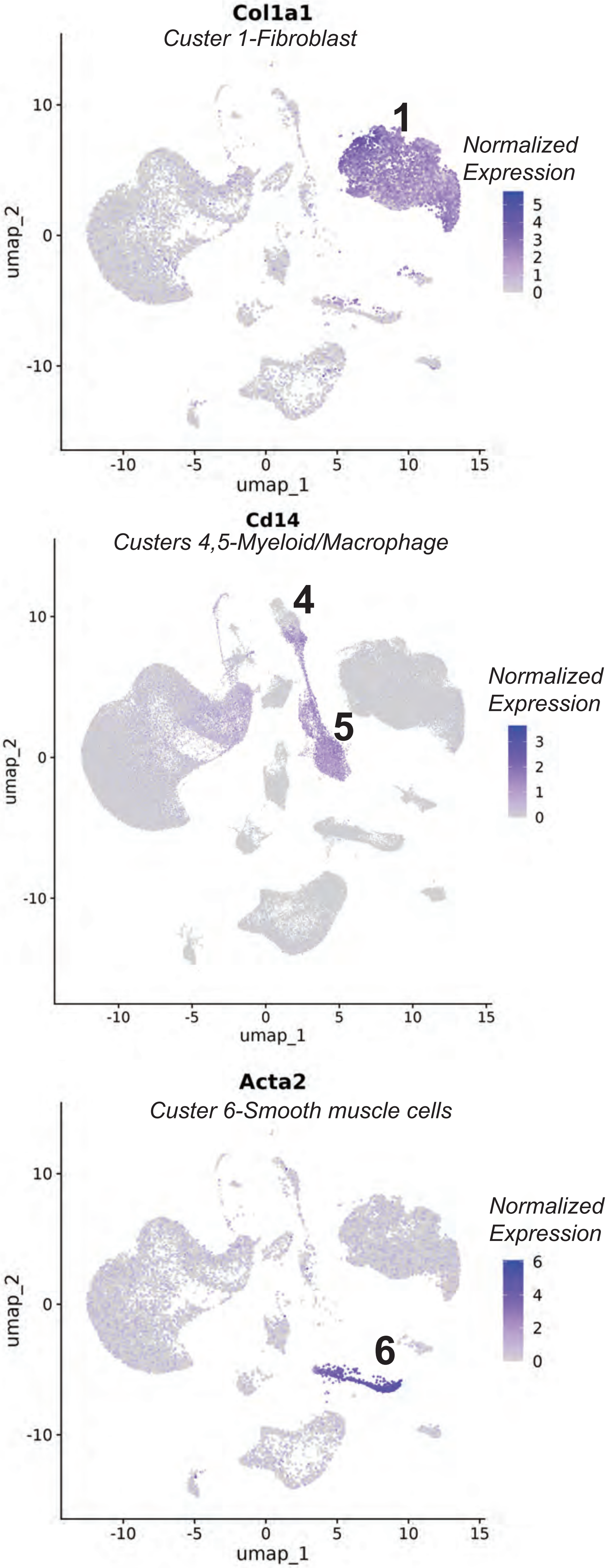

### Supplemental Figure 4

#### Supplemental Figure 4

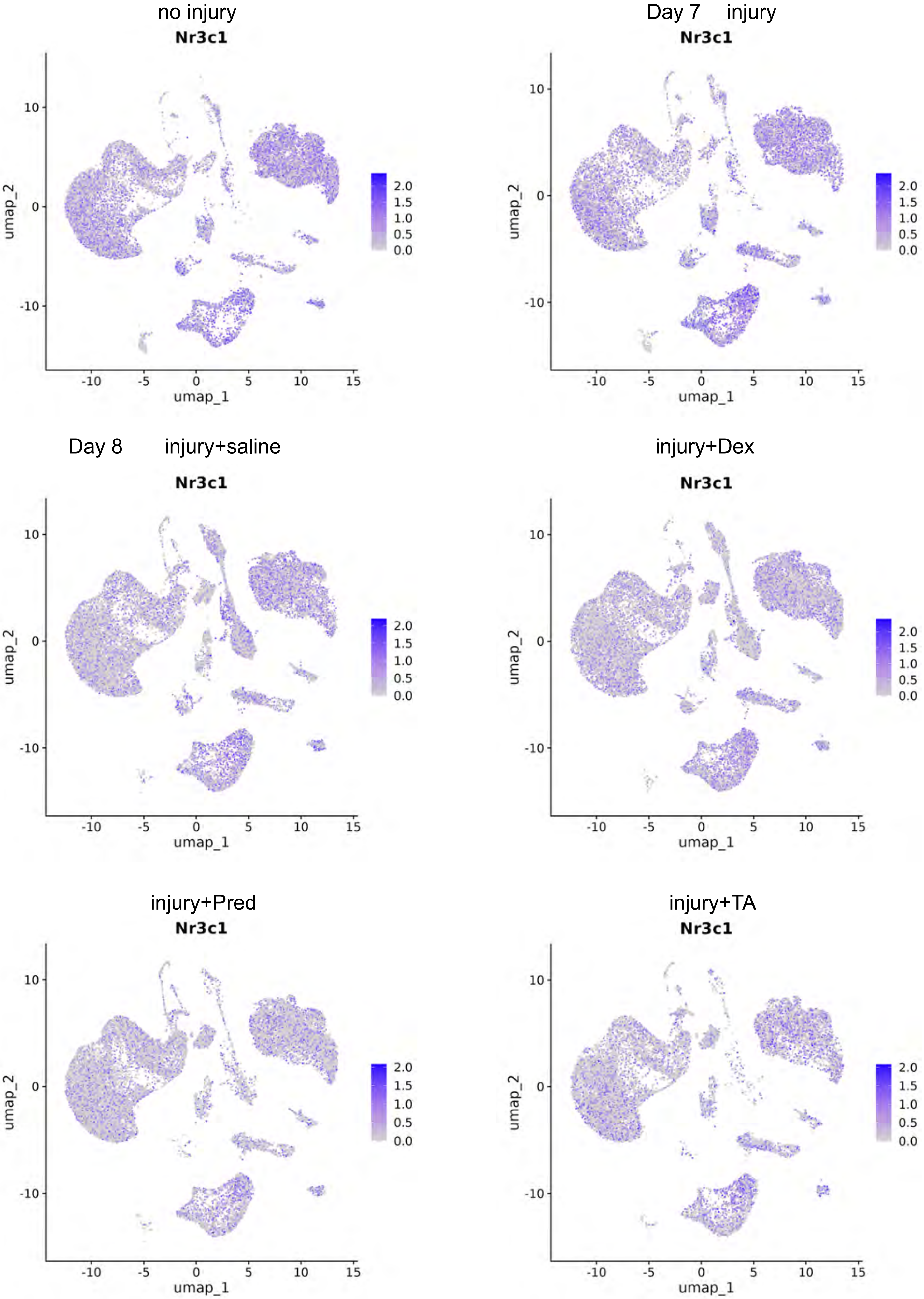
