## Supplemental Table 2 for "Single-Cell Analysis Reveals Ligand-Specific Glucocorticoid Control of Fibroblast Fate and Immune Resolution During Vocal Fold Repair"

| Clusters | Non-injured (%) | Injured (%) |
| --- | --- | --- |
| 0 Basal epithelial progenitor | 23.6 | 17.5 |
| 1 Fibroblast | 46.3 | 31.8 |
| 2 Secretory epithelial cells | 8.3 | 8.0 |
| 3 Endothelial cells | 7.3 | 13.5 |
| 4 Myeloid/APC | 1.6 | 4.4 |
| 5 Activated Macrophages | 3.7 | 5.1 |
| 6 Smooth Muscle Cells | 0.03 | 0.3 |
| 7 Myogenic progenitor | 3.1 | 7.9 |
| 8 Multipotent basal progenitor | 1.1 | 0.7 |
| 9 Proliferating/cycling cells | 0.5 | 1.0 |
| 10 T cell | 1.5 | 3.9 |
| 11 Luminal epithelial cells | 0.5 | 1.4 |
| 12 Schwann cell | 0.6 | 1.9 |
| 13 Erythroblast | 1.2 | 1.7 |
| 14 Lymphatic endothelial cells | 0.5 | 0.7 |
| 15 Ciliated epithelial cells | 0.4 | 0.3 |
