## Supplemental Table 4 for "Single-Cell Analysis Reveals Ligand-Specific Glucocorticoid Control of Fibroblast Fate and Immune Resolution During Vocal Fold Repair"

| **Clusters** | **# of genes** | **DEG**  Log2FC>1 | **% DEG** | **CHEA** | **MSIG** | **KEGG** |
| --- | --- | --- | --- | --- | --- | --- |
| 0 Basal epithelial progenitor | 525 | 26 | 26 | NR3C1 | G2-M; EMT | Cell cycle |
| 1 Fibroblast | 560 | 123 | 123 | SUZ12 | EMT | Cytoskeleton |
| 2 Secretory epithelial cells | 420 | 34 | 34 | STAT3 | EMT | Cell cycle |
| 3 Endothelial cells | 389 | 29 | 29 | SUZ121 | EMT | N-gylcan biosynthesis |
| 4 Myeloid/APC | 212 | 73 | 73 | TCF4 | KRAS | AML |
| 5 Activated Macrophages | 594 | 199 | 199 | CEBPD | EMT | Cytoskeleton |
| 6 Smooth Muscle Cells | 316 | 81 | 81 | ESR1 | E2 response | Mineral absorption |
| 7 Myogenic progenitor | 60 | 11 | 11 | PPAR | FA metabolism | ER processing |
| 8 Multipotent basal progenitor | 35 | 24 | 24 | NR3C1 | EMT | Integrin signaling |
| 9 Proliferating/cycling cells | 33 | 10 | 10 | FOXO1 | EMT | PI3K |
| 10 T cell | 25 | 24 | 24 | LEF1 | IL2/STAT5 | HIPPO signaling |
| 11 Luminal epithelial cells | 22 | 11 | 11 | CEBPD | UV response | Protein degradation |
| 12 Schwann cell | 4 | 3 | 3 | *NA* | *NA* | *NA* |
| 13 Erythroblast | 166 | 95 | 95 | YAP1 | EMT | AGE/RAGE signaling |
| 14 Lymphatic endothelial cells | 36 | 3 | 3 | *NA* | *NA* | *NA* |
| 15 Ciliated epithelial cells | 525 | 26 | 26 | NR3C1 | G2-M; EMT | Cell cycle |
