## Supplemental Table 6 for "Single-Cell Analysis Reveals Ligand-Specific Glucocorticoid Control of Fibroblast Fate and Immune Resolution During Vocal Fold Repair"

| Clusters | Saline | Dex | Pred | TA | Saline | Dex | Pred | TA |
| --- | --- | --- | --- | --- | --- | --- | --- | --- |
| 0 Basal epithelial progenitor | 22.4 | 23.8 | 31.8 | 33.3 | 29.0 | 30.6 | 29.2 | 39.9 |
| 1 Fibroblast | 20.1 | 27.4 | 26.1 | 22.2 | 27.2 | 30.2 | 22.3 | 18.9 |
| 2 Secretory epithelial cells | 9.5 | 11.4 | 16.6 | 12.8 | 9.6 | 9.9 | 10.4 | 18.9 |
| 3 Endothelial cells | 8.1 | 11.2 | 9.8 | 12.3 | 12.6 | 9.6 | 15.1 | 7.6 |
| 4 Myeloid/APC | 10.1 | 5.7 | 1.4 | 0.82 | 1.9 | 2.8 | 2.8 | 2.7 |
| 5 Activated Macrophages | 2.6 | 3.4 | 2.8 | 4.2 | 3.9 | 4.0 | 4.8 | 2.7 |
| 6 Smooth Muscle Cells | 14.8 | 6.4 | 1.4 | 0.26 | 0.1 | 0.29 | 0.22 | 0.20 |
| 7 Myogenic progenitor | 2.2 | 2.1 | 1.5 | 2.7 | 5.3 | 2.7 | 5.6 | 1.0 |
| 8 Multipotent basal progenitor | 2.8 | 2.2 | 2.4 | 2.7 | 1.5 | 1.9 | 0.77 | 1.3 |
| 9 Proliferating/cycling cells | 2.1 | 2.2 | 2.8 | 3.1 | 0.6 | 0.74 | 0.84 | 1.3 |
| 10 T cell | 0.09 | 0.99 | 0.15 | 0.12 | 2.2 | 2.4 | 2.4 | 2.2 |
| 11 Luminal epithelial cells | 1.2 | 1.4 | 1.0 | 2.8 | 0.8 | 0.38 | 0.52 | 0.38 |
| 12 Schwann cell | 1.1 | 0.92 | 0.74 | 1.3 | 1.8 | 0.91 | 1.9 | 0.31 |
| 13 Erythroblast | 0.4 | 0.18 | 0.31 | 0.45 | 1.5 | 0.18 | 2.3 | 1.5 |
| 14 Lymphatic endothelial cells | 1.0 | 0.08 | 0.58 | 0.54 | 1.5 | 1.4 | 0.89 | 0.61 |
| 15 Ciliated epithelial cells | 0.43 | 0.01 | 0.59 | 0.27 | 0.4 | 0.12 | 0.05 | 0.25 |

Percentage of cells assigned to each transcriptionally defined cluster at Day and Day 37 post-injury and 1 and 30 days post GC treatment with saline, dexamethasone (Dex), methylprednisolone (Pred), or triamcinolone acetonide (TA). Values represent the relative proportion of cells within each sample, normalized to 100%.
